# Glucagon-responsive NME3 contributes to hepatic mitochondrial adaptation during fasting

**DOI:** 10.64898/2026.12.03.771040

**Authors:** Naama Miron-Meir, Hadar Bar-Dagan, Rachel Barkan-Michaeli, Sergey Malitsky, Maxim Itkin, Kfir Sharabi

## Abstract

Glucagon coordinates hepatic metabolism during fasting, yet how it remodels hepatocyte mitochondria remains poorly understood. Using unbiased proteomic profiling, we found that glucagon increased nucleoside diphosphate kinase 3 (NME3) abundance in mitochondrial fractions from primary mouse hepatocytes without a detectable change in *Nme3* mRNA. In chow-fed mice, liver-directed *Nme3* knockdown lowered fasting blood glucose and increased circulating non-esterified fatty acids. Following Western diet feeding, both measures were comparable between groups despite sustained knockdown. Hepatic *Nme3* depletion also altered relative nucleotide abundances and yielded smaller, rounder mitochondria in fasted livers. In primary hepatocytes, *Nme3* knockdown lowered the cellular NAD⁺/NADH ratio and, upon fatty acid loading, increased neutral lipid accumulation and reduced β-hydroxybutyrate production. *Nme3* silencing attenuated glucagon-induced LC3B-II accumulation. In control hepatocytes, glucagon increased the proportion of cells with acidified mt-Keima, consistent with increased delivery of mitochondria to lysosomes during mitophagy. This increase was smaller after *Nme3* knockdown, highlighting NME3’s contribution to glucagon-induced mitophagy. These findings identify NME3 as a glucagon-responsive mitochondrial protein that contributes to hepatic adaptation to fasting. More broadly, glucagon’s actions on hepatic mitochondria may help explain how sustained glucagon receptor activation contributes to increased energy expenditure and weight loss with long-acting glucagon-based therapies, including dual- and triple-receptor agonists.

## Introduction

The liver plays a central role in maintaining systemic energy homeostasis during the transition between fed and fasting states^1^. During fasting, declining insulin and rising glucagon levels initiate a coordinated hepatic program that increases glucose production and shifts hepatic metabolism toward the utilization of lipid-derived substrates, including increased fatty acid oxidation and, during more prolonged fasting, ketogenesis^2,3^. Accommodating this transition requires more than regulation of individual metabolic enzymes; hepatocyte mitochondria must adapt their substrate utilization, redox state, and functional capacity to meet the changing energetic and biosynthetic demands of fasting^4^. In hepatocytes, glucagon engages mitochondrial Ca²⁺ signaling linked to gluconeogenesis^5^, raising the possibility that it also coordinates mitochondrial adaptation to nutrient deprivation. Although the canonical cytoplasmic signaling pathways downstream of the glucagon receptor, particularly the cAMP/PKA axis, have been extensively characterized^6^, the mechanisms through which glucagon engages mitochondrial remodeling and quality-control pathways remain poorly understood. Defining these mechanisms has gained additional relevance with the emergence of long-acting metabolic therapeutics that activate both the glucagon and GLP-1 receptors^7^.

Mitochondria adapt to changes in nutrient availability through coordinated changes in metabolism, structure, and quality control^8^. Mitochondrial fusion and fission dynamically remodel the mitochondrial network and influence substrate utilization and metabolic flexibility^9^, while fission can facilitate the segregation and selective removal of mitochondria through mitophagy^10^. These processes are increasingly recognized not simply as responses to mitochondrial damage, but as components of physiological adaptation to changes in nutrient availability and metabolic demand^11^. This is particularly relevant in hepatocytes, where fasting markedly changes mitochondrial substrate flux and places sustained demands on oxidative metabolism^3^. Glucagon has long been known to stimulate hepatic autophagy^12^, and BNIP3 has been shown to mediate glucagon-induced mitophagy in the liver^13^. Whether proteins that remodel mitochondrial membranes contribute to this mitophagic response remains unclear.

Nucleoside diphosphate kinase 3 (NME3) is an outer mitochondrial membrane member of the NDPK family with functions that extend beyond nucleotide phosphotransfer^14^. NME3 binds phosphatidic acid at the outer mitochondrial membrane and promotes tethering and fusion between mitochondria^14,15^. More recently, NME3 has emerged as a regulator of mitochondrial quality control. Under hypoxia, NME3 stabilizes DRP1 and supports mitochondrial fission and mitophagy^16^. Following mitochondrial depolarization, NME3 promotes the release of mitochondria from endoplasmic reticulum tethering and enables PRKN activation through PLD6-dependent phosphatidic acid signaling^17^. Despite these functions, whether NME3 participates in physiological metabolic adaptation in the liver, or is regulated by fasting-associated hormonal signals, is unknown.

Here, using unbiased proteomic profiling of mitochondria isolated from glucagon-stimulated primary hepatocytes, we identified NME3 as a glucagon-responsive mitochondrial protein. We therefore investigated whether NME3 contributes to the mitochondrial and metabolic response to glucagon and fasting. Hepatic NME3 depletion altered fasting glucose and lipid homeostasis and induced broad remodeling of nucleotide and redox-associated metabolism. Loss of NME3 was further associated with altered mitochondrial morphology, redox balance, and fatty acid utilization in hepatocytes and disrupted glucagon-responsive mitochondrial quality-control pathways. Notably, several systemic metabolic consequences of hepatic NME3 depletion observed under chow conditions were attenuated after Western diet feeding, indicating that NME3’s contribution to hepatic metabolism is sensitive to nutritional context. Together, our findings identify NME3 as a component of the hepatic mitochondrial response to glucagon and support a model in which glucagon-dependent mitochondrial quality control contributes to hepatocytes’ metabolic adaptation to fasting.

## Results

### Identification of NME3 as a glucagon-responsive mitochondrial protein

To determine whether glucagon acutely remodels the mitochondrial proteome of hepatocytes, we performed label-free quantitative proteomics on mitochondria isolated from glucagon-stimulated primary mouse hepatocytes. Freshly isolated hepatocytes were treated with glucagon or vehicle for 3 h. We then isolated crude mitochondrial fractions and briefly treated them with trypsin to remove cytosolic proteins associated with the outer membrane^18^. LC-MS/MS analysis quantified 1,453 protein groups. Of these, 698 (48%) are annotated in MitoCarta3.0, compared with 5.5% of the mouse proteome, and they accounted for 84% of the total MS signal (range 83-86% across samples; Fig. S1A). Peroxisomal proteins, which co-sediment with mitochondria in crude preparations, were the main non-mitochondrial component (3.8% of signal). Compartment composition was similar between glucagon- and vehicle-treated samples (Fig. S1A).

Because the aim was to identify changes within mitochondria, protein abundances were normalized to MitoCarta3.0 matrix and inner-membrane proteins. This expresses each protein per unit of mitochondrial content and makes the comparison insensitive to small differences in the amount of co-purifying non-mitochondrial material, which was slightly lower in glucagon-treated fractions (Fig. S1B). The adjustment was small (≤0.11 log2 per sample), and the main findings were the same when data were normalized to total protein (Table S1). Acute glucagon treatment produced modest changes: 114 proteins differed at nominal p < 0.05 (moderated *t*-test) (Fig. 1A). Among the proteins increased by glucagon was SLC25A25, a mitochondrial ATP-Mg/Pi carrier previously reported to be transcriptionally induced by glucagon and fasting^19^. This increase supports the screen’s ability to detect glucagon-responsive mitochondrial proteins. The screen also identified NME3, an outer mitochondrial membrane nucleoside diphosphate kinase, as the most significantly increased mitochondrial protein (Fig. 1A). NME3 abundance increased 1.5-fold (p = 0.006), with every glucagon-treated sample above every vehicle-treated sample (Fig. 1B, left). The increase was specific to NME3 and did not reflect a general change in the outer membrane: outer mitochondrial membrane proteins as a group were unchanged (median log2 fold change −0.04, n = 45), and no other outer membrane protein increased to a comparable extent (Fig. 1B, right). The other NDPK isoform detected, NME2, was also unchanged (1.1-fold, p = 0.55). Unlike *Slc25a25*, *Nme3* mRNA levels were not altered by glucagon, indicating that NME3 is regulated post-transcriptionally (Fig. 1C).

**Figure 1.**
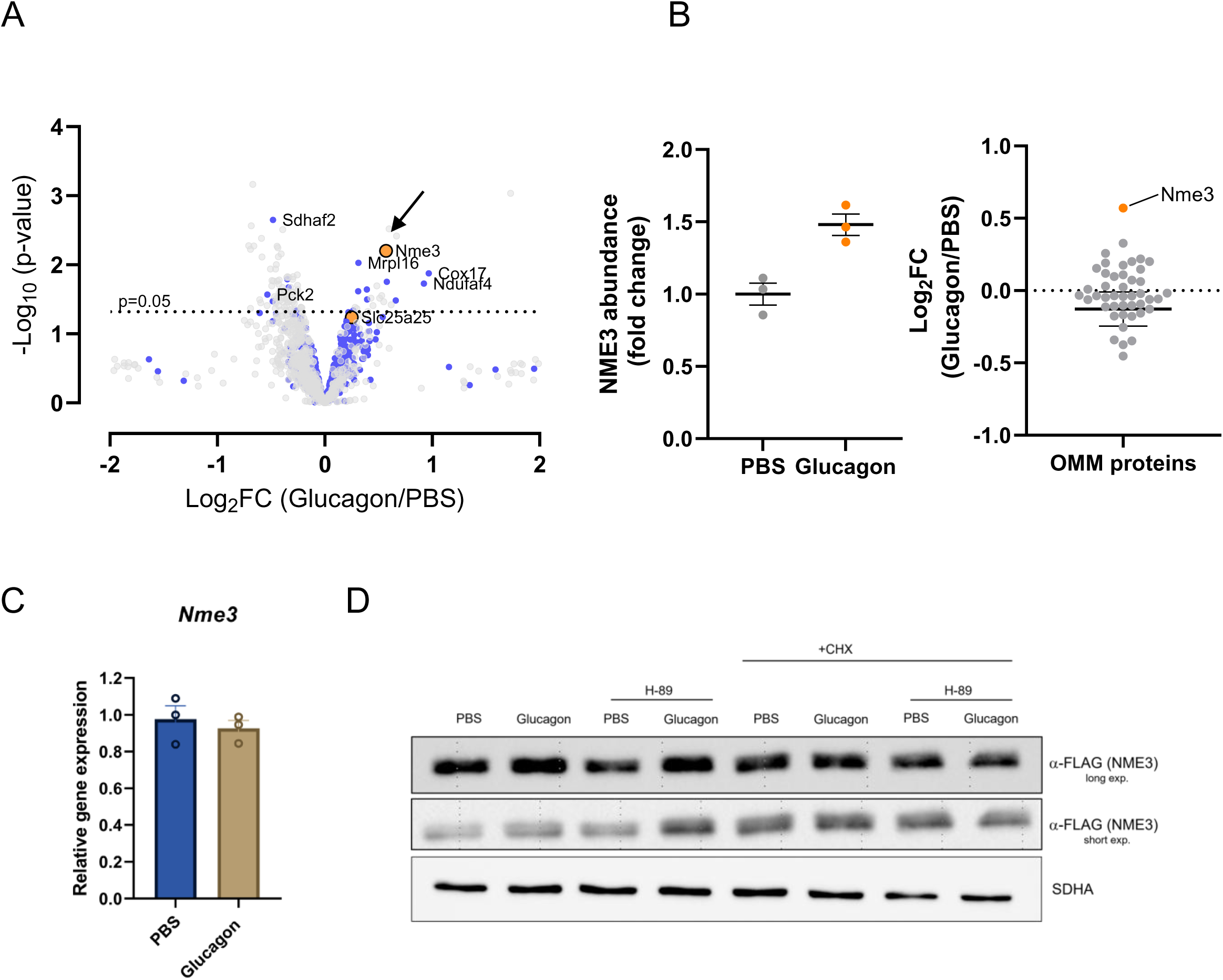
Glucagon increases mitochondrial NME3 abundance without changing *Nme3* mRNA expression. (**A**) Volcano plot of proteins quantified after 3 h of PBS or glucagon (100 nM) treatment. Mitochondrial proteins are shown in blue, cytoplasmic proteins in gray, and NME3 in orange. The dotted line denotes *p* = 0.05. (**B**) Left, NME3 abundance in the proteomics samples, expressed relative to PBS. Right, glucagon/PBS log_2_ fold changes for all MitoCarta3.0 outer mitochondrial membrane (OMM) proteins quantified (n = 45); NME3 is highlighted in orange. Proteomics data represent three technical replicates. The *p-*value for NME3 was obtained from a moderated *t*-test with empirical Bayes variance estimation across all quantified proteins. (**C**) Relative *Nme3* mRNA expression after PBS or glucagon treatment; analyzed by *t*-test. Error bars represent SEM. (**D**) FLAG-NME3 immunoblot of mitochondrial fractions from primary hepatocytes treated with PBS or glucagon, with or without cycloheximide (CHX) and H-89. Short and long FLAG exposures are shown; SDHA serves as the loading control.

Two compartment-level patterns were also apparent. First, non-mitochondrial proteins were generally lower in mitochondrial fractions from glucagon-treated hepatocytes, including ER (81% decreased; median log2 fold change −0.16), nuclear (75%; −0.21), and secretory-pathway proteins, whereas peroxisomal proteins, which co-sediment with mitochondria, were unchanged (Fig. S1B). This pattern suggests that glucagon alters the composition of material that co-purifies with mitochondria. One possibility is reduced association of mitochondria with other organelles, including ER contact sites (mitochondria-associated membranes), which are regulated by nutritional state in the liver^20,21^; the tethering proteins PTPIP51 (RMDN3) and Sigma-1 receptor decreased in parallel with other ER proteins. Alternatively, glucagon-induced changes in mitochondrial volume or density may alter fractionation^22^. These possibilities cannot be distinguished from the present data. Second, after normalization, intermembrane space (IMS) proteins were modestly increased as a group (median log2 fold change +0.20; Fig. S1C). Among resident IMS proteins (excluding those with major extramitochondrial pools), 13 of 15 increased. These included several small cysteine-motif proteins imported through the MIA40 pathway (COX17, CHCHD2, CHCHD7, COA6), although cytochrome c was decreased. Whether this reflects altered IMS protein import or differences in outer-membrane integrity during trypsin treatment remains to be determined. Respiratory chain complexes, the TCA cycle, fatty acid oxidation, and the protein import machinery were unchanged (Fig. S1D). Together, these data indicate that acute glucagon does not broadly remodel the mitochondrial proteome but selectively affects a small number of proteins, with NME3 showing the most consistent increase.

Because commercially available antibodies do not reliably detect endogenous NME3 protein, we expressed FLAG-tagged NME3 in primary hepatocytes and examined its abundance in isolated mitochondrial fractions following glucagon stimulation. Glucagon increased mitochondrial NME3 protein levels, and inhibition of PKA with H-89 did not markedly change the response to glucagon (Fig. 1D). In addition to NME3 lacking a PKA target sequence, this suggests that PKA signaling is not required for NME3 mitochondrial localization. However, NME3 mitochondrial localization was not increased when the hepatocytes were preincubated with cycloheximide before glucagon stimulation, suggesting that either translation of NME3 or translation of a different protein is required for NME3’s mitochondrial localization. Because NME3 has been implicated in mitochondrial dynamics and quality control, yet has not been studied in the context of hepatic glucagon signaling, we selected NME3 for further investigation.

### Hepatic *Nme3* knockdown lowers fasting glycemia and increases circulating nonesterified fatty acids (NEFA) *in vivo*

To determine the metabolic consequences of hepatic *Nme3* depletion *in vivo*, mice were treated with AAV-sh*Nme3*, resulting in a marked reduction in hepatic *Nme3* expression (Fig. 2A). Given the mitochondrial localization of NME4 and NME6^23^, we examined whether hepatic *Nme3* knockdown altered expression of either paralog. Hepatic *Nme4* and *Nme6* mRNA levels were comparable between AAV-shCtrl and AAV-sh*Nme3* mice (Fig. S2A). Body weight was unaffected by *Nme3* knockdown (Fig. 2B). Blood glucose concentrations were comparable between groups in the fed state; however, following a 6-h fast, AAV-sh*Nme3* mice exhibited significantly lower glycemia than control mice (Fig. 2C). Thus, the effect of hepatic *Nme3* depletion on glycemia emerged under fasting conditions, when hepatic glucagon action is increased. Consistent with this phenotype, AAV-sh*Nme3* mice displayed lower absolute blood glucose concentrations during glucose, pyruvate, and insulin tolerance tests, resulting in reduced glucose AUCs (Fig. 2D-F). Because the mice also entered these challenges with lower fasting glycemia, however, these differences do not necessarily indicate altered glucose tolerance, gluconeogenic capacity, or insulin sensitivity, but may largely reflect the lower baseline glucose concentration associated with hepatic *Nme3* depletion.

**Figure 2.**
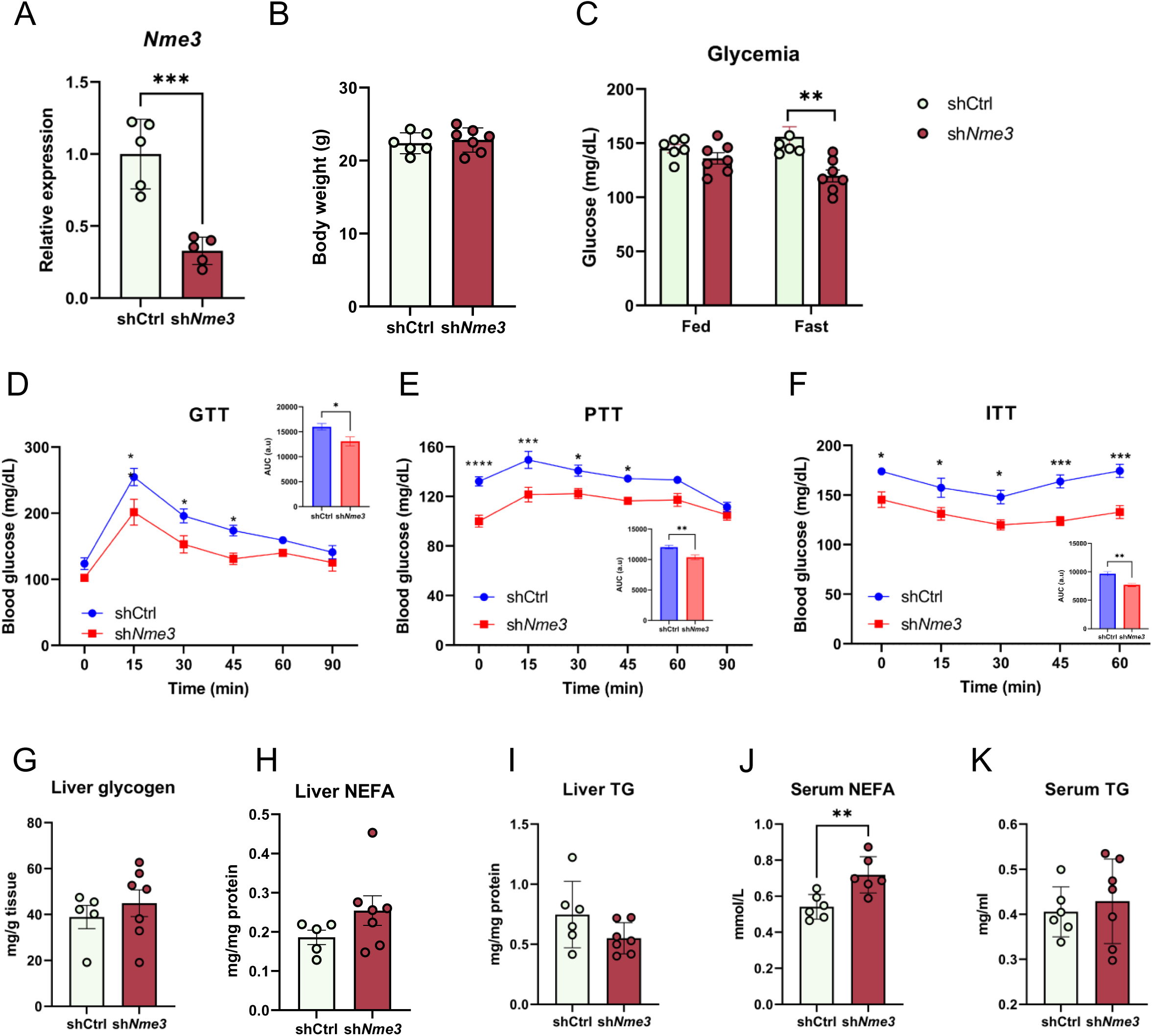
Hepatic *Nme3* knockdown lowers fasting blood glucose and raises serum non-esterified fatty acids in chow-fed mice. Mice received an adeno-associated viral vector encoding either a control shRNA (AAV-shCtrl) or an *Nme3*-targeting shRNA (AAV-sh*Nme3*). (**A**) Relative hepatic *Nme3* mRNA expression. (**B**) Body weight. (**C**) Blood glucose in the fed state and after a 6-h fast. (**D-F**) Blood glucose time courses during glucose (GTT), pyruvate (PTT), and insulin (ITT) tolerance tests, respectively. After a 6-h fast, mice received glucose (2 g/kg) or pyruvate (2.5 g/kg) by oral gavage. For the ITT, mice received insulin (0.75 U/kg) by intraperitoneal injection after a 4-h fast. Insets show the area under each blood glucose curve (AUC). (**G-I**) Hepatic glycogen, non-esterified fatty acids (NEFA), and triglycerides (TG), respectively, after a 6 h fast. Hepatic NEFA and TG were normalized to liver protein content. (**J, K**) Serum NEFA and TG, respectively, after a 6 h fast. Data are mean ± SEM. Each dot in A-C and G-K represents one mouse. *P < 0.05, **P < 0.01, ***P < 0.001, ****P < 0.0001.

We next examined hepatic and circulating metabolic parameters that could accompany the fasting glucose phenotype. Biochemical analysis of liver homogenates detected no difference in hepatic glycogen content between fasted shCtrl and sh*Nme3* mice (Fig. 2G). However, hematoxylin and eosin (H&E)-stained sections from sh*Nme3* livers showed areas of hepatocyte cytoplasmic clearing, and transmission electron microscopy revealed focal clusters of electron-dense cytoplasmic granules suggestive of glycogen (Fig. S2B). If these granules represent glycogen, the apparent discrepancy could reflect differences in its spatial distribution. Greater clustering within individual hepatocytes or concentration in particular lobular regions could make glycogen deposits more prominent microscopically despite similar glycogen content in tissue homogenates. Other cytoplasmic alterations could also contribute to the clearing observed H&E. Hepatic non-esterified fatty acid (NEFA) content trended toward an increase in AAV-sh*Nme3* mice but did not reach statistical significance when normalized to liver protein content, whereas hepatic triglyceride levels were unchanged (Fig. 2H,I). In contrast, circulating NEFA concentrations were significantly elevated following hepatic *Nme3* knockdown, while serum triglyceride levels were unaffected (Fig. 2J,K). Importantly, *Nme3* expression in white adipose tissue was unchanged, supporting the liver-directed specificity of the knockdown (Fig. S3A). Moreover, the increase in circulating NEFA was not accompanied by detectable changes in adipose HSL phosphorylation (Fig. S3B), suggesting that enhanced adipose tissue lipolysis did not account for the elevated circulating NEFA. Together, these findings demonstrate that hepatic *Nme3* depletion produces a metabolic phenotype that becomes apparent during fasting, characterized by lower blood glucose and elevated circulating NEFA, without changes in body weight, hepatic glycogen, or triglyceride abundance.

### Western diet attenuates the metabolic effects of hepatic *Nme3* knockdown

To determine whether the metabolic effects of hepatic *Nme3* depletion are maintained under diet-induced metabolic stress, mice receiving liver-directed AAV-sh*Nme3* were challenged with a Western diet (WD). Hepatic *Nme3* knockdown remained robust at the end of the experiment (Fig. 3A), while body weight gain during WD feeding was comparable between control and sh*Nme3* mice (Fig. 3B). We next assessed glycemia in the same cohort before and after the dietary challenge. Under chow conditions, hepatic *Nme3* knockdown reduced fasting glycemia, whereas glucose concentrations following refeeding were comparable between groups (Fig. 3C), consistent with the fasting-dependent phenotype observed in the chow-fed cohort. Following WD feeding, however, fasting glycemia was no longer different between groups, and refed glucose levels also remained comparable (Fig. 3C). Thus, the reduction in fasting glucose associated with hepatic *Nme3* depletion under chow conditions was attenuated following WD exposure. Consistent with this loss of the fasting glycemic phenotype, glucose and pyruvate tolerance tests performed after WD feeding showed no significant differences between groups, with comparable AUC values (Fig. 3D, E). During the insulin tolerance test, sh*Nme3* mice showed a modest tendency toward lower glucose concentrations at intermediate time points, but the overall response and AUC were not significantly different between groups (Fig. 3F). These results therefore provide no clear evidence for altered glucose tolerance, pyruvate-driven glucose production, or insulin sensitivity following hepatic *Nme3* depletion under WD conditions.

**Figure 3.**
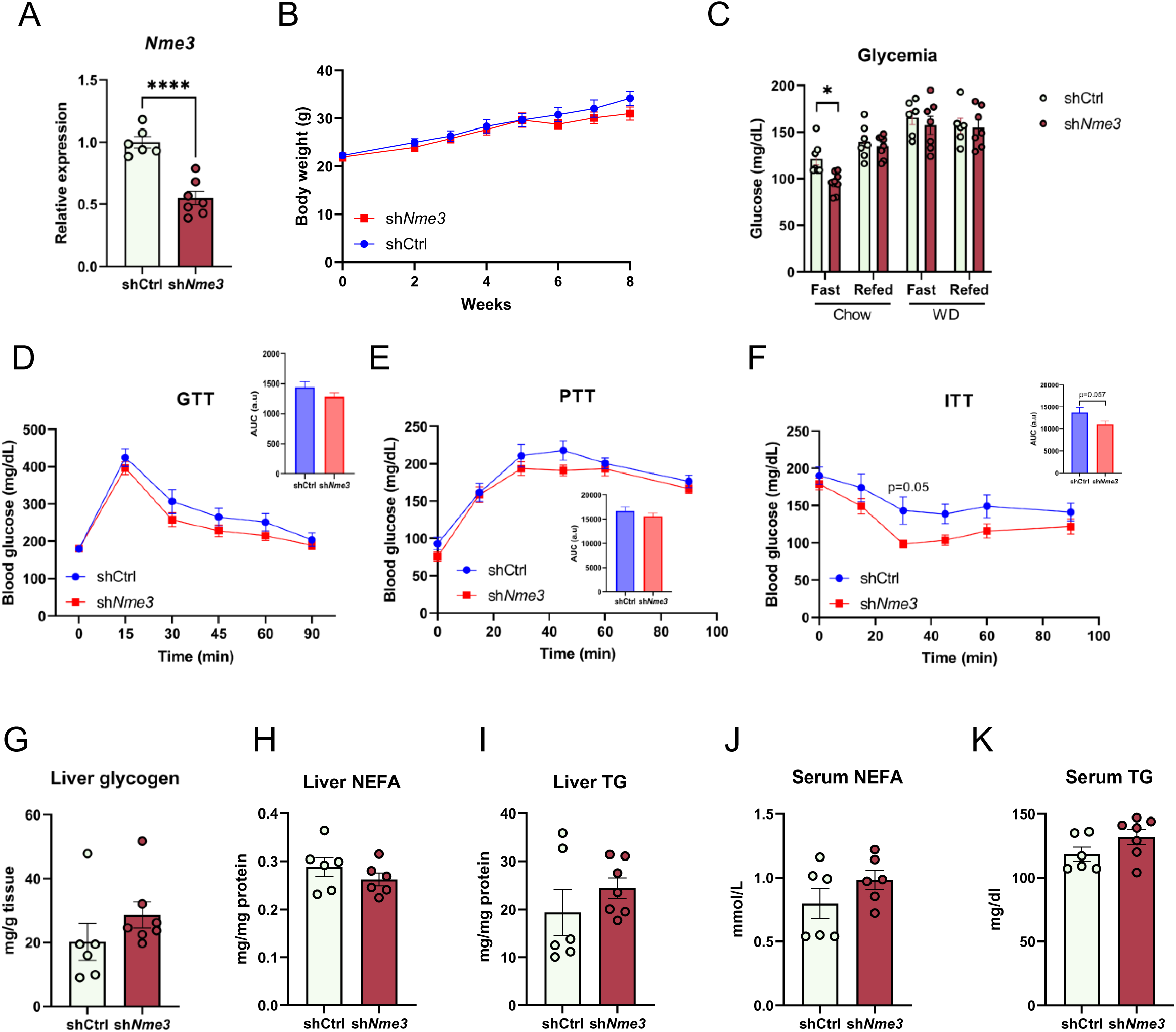
Fasting blood glucose is comparable between control and hepatic Nme3 knockdown mice after Western diet feeding. Mice receiving AAV-shCtrl or AAV-sh*Nme3* were switched from chow to a Western diet (WD) for 8 weeks. (**A**) Relative hepatic *Nme3* mRNA expression at the end of WD feeding. (**B**) Body weight over the 8 weeks of WD feeding. (**C**) Blood glucose after a 6 h fast and after 3 h of refeeding, measured in the same cohort on chow and again on WD. The shCtrl and sh*Nme3* groups were compared within each of the four diet and feeding conditions using Sidak’s adjustment for multiple comparisons. (**D-F**) Blood glucose time courses during glucose (GTT), pyruvate (PTT), and insulin (ITT) tolerance tests after WD feeding. Mice received glucose (2 g/kg) or pyruvate (2.5 g/kg) by oral gavage after a 6 h fast, or insulin (0.75 U/kg) by intraperitoneal injection after a 4 h fast. Insets show the area under each blood glucose curve (AUC). (**G-I**) Hepatic glycogen, non-esterified fatty acids (NEFA), and triglycerides (TG), respectively. Hepatic NEFA and TG were normalized to liver protein content. (**J, K**) Serum NEFA and TG, respectively. Liver and serum samples were collected after a 6 h fast. Data are mean ± SEM. Each dot in A, C, and G-K represents one mouse. *P < 0.05, ****P < 0.0001.

We further examined hepatic and circulating metabolic parameters at the end of WD feeding. Liver glycogen, hepatic NEFA, and hepatic triglyceride levels were comparable between groups (Fig. 3G–I). Similarly, neither serum NEFA nor serum triglyceride concentrations differed significantly between control and sh*Nme3* mice (Fig. 3J,K). Notably, the increase in circulating NEFA observed following hepatic *Nme3* knockdown under chow conditions was therefore not maintained after WD feeding.

Together, these findings indicate that the metabolic consequences of hepatic *Nme3* depletion are strongly influenced by nutritional context. In particular, the reduction in fasting glycemia and elevation in circulating NEFA observed under chow conditions are largely lost following WD feeding.

### Hepatic *Nme3* depletion alters purine and nucleotide metabolism during fasting

To define the metabolic consequences of hepatic *Nme3* depletion *in vivo*, we performed polar metabolite profiling of livers from chow-fed AAV-shCtrl and AAV-sh*Nme3* mice after a 6-h fast. After correction for a global difference in sample concentration, 50 of 334 detected metabolites differed between groups (p < 0.05; 29 increased, 21 decreased), four of which remained significant after correction for multiple testing (4-guanidinobutyrate, uric acid, riboflavin and N-acetylmethionine; FDR < 0.1) (Fig. 4A). Pathway analysis ranked purine metabolism among the top pathways, together with arginine and proline, taurine and hypotaurine, riboflavin, and folate-dependent one-carbon metabolism, whereas central carbon pathways, including glycolysis and the TCA cycle, were unaffected (Fig. 4B). Given the group size (n = 4), no pathway reached FDR < 0.1, and we therefore examined individual metabolites within purine and nucleotide metabolism.

**Figure 4.**
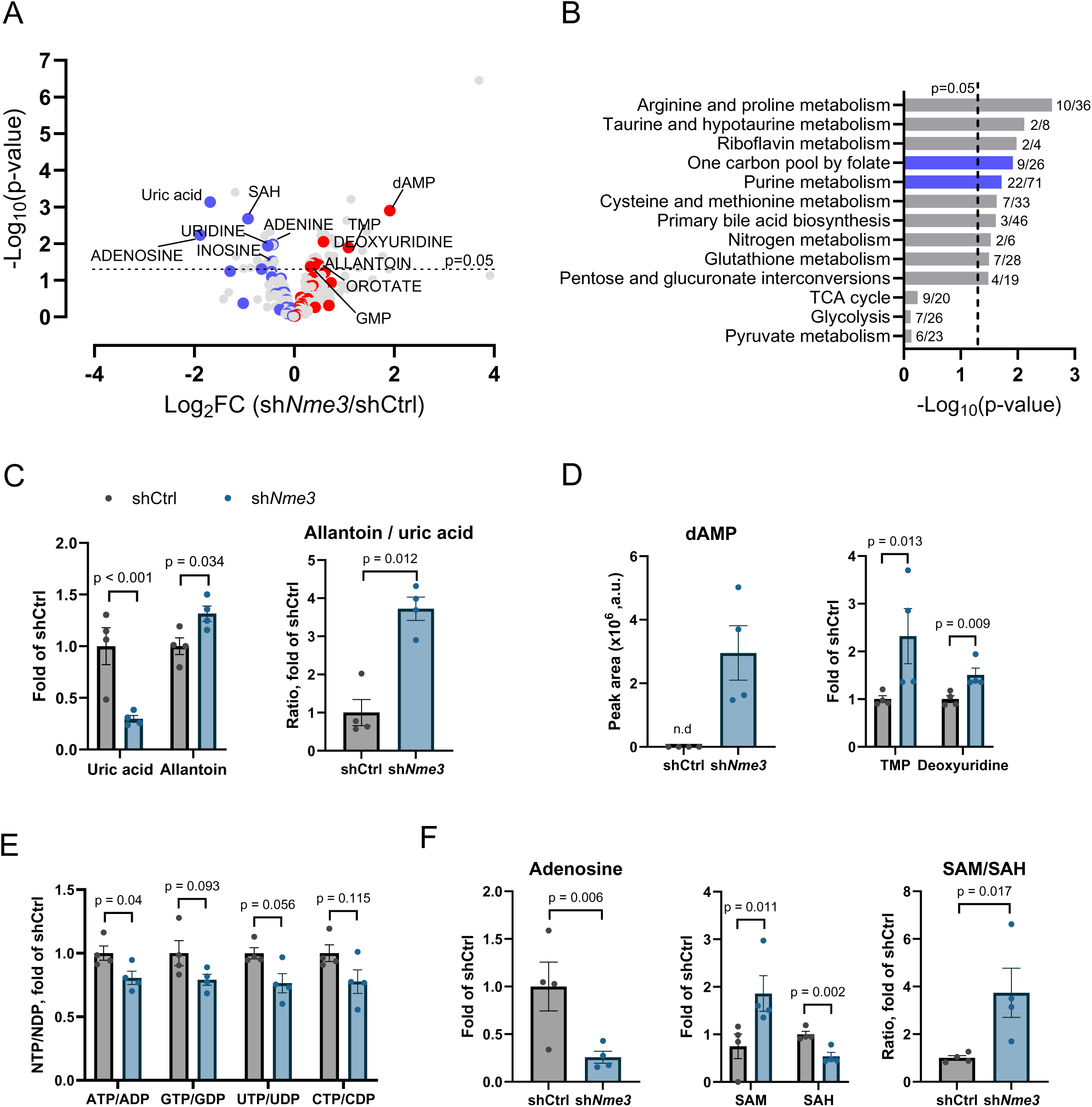
Hepatic *Nme3* depletion alters purine catabolism and nucleotide pools in the fasted liver. Polar metabolite profiling of livers from chow-fed AAV-shCtrl and AAV-sh*Nme3* mice after a 6-h fast. (**A**) Volcano plot of 334 metabolites. Metabolites in purine, pyrimidine, and deoxynucleotide-related metabolism are colored by direction of change (red, increased; blue, decreased in sh*Nme3*); all other metabolites are grey. The dashed line marks *p* = 0.05. (**B**) Pathway analysis of the PQN-normalized metabolite profile (MetaboAnalyst, KEGG *Mus musculus*, globaltest). Pathways with p < 0.05 are shown, ranked by -log₁₀(p), with central carbon pathways included for reference. Numbers indicate matched/total compounds per pathway. (**C**) Hepatic urate and allantoin, and the allantoin-to-uric acid ratio. (**D**) dAMP (peak area; not detected in any shCtrl liver), TMP and deoxyuridine. ND, Not detected. (**E**) Triphosphate-to-diphosphate ratios for adenine, guanine, uracil and cytosine nucleotides. (**F**) Adenosine, S-adenosylmethionine (SAM) and S-adenosylhomocysteine (SAH), and the SAM/SAH ratio. Bars show mean ± SEM, with each dot an individual mouse; n = 4 per group. *p*-values for individual metabolites are from a moderated *t*-test on log₂-transformed PQN data (A, C, D, F).

*Nme3* knockdown reduced hepatic adenosine (3.7-fold) and uric acid (3.2-fold), whereas allantoin, the product of urate oxidation, was modestly increased (1.3-fold), raising the allantoin-to-uric acid ratio 4.2-fold (Fig. 4C). In contrast, deoxynucleotides accumulated: dAMP was detected in all sh*Nme3* livers but in none of the controls, and TMP and deoxyuridine were increased 2.1- and 1.5-fold, respectively (Fig. 4D). Triphosphate-to-diphosphate ratios were lower for all four ribonucleotides, reaching significance for ATP/ADP (Fig. 4E). The decrease in adenosine was accompanied by lower S-adenosylhomocysteine (SAH) and an increase in the SAM/SAH ratio (Fig. 4F), consistent with the coupling of adenosine and SAH through SAH hydrolase. Given the nucleoside diphosphate kinase activity of NME3, these changes are consistent with altered hepatic nucleotide homeostasis following *Nme3* depletion. Because steady-state abundances do not report flux, however, these data do not distinguish altered nucleotide phosphotransfer from changes in nucleotide synthesis, salvage, or turnover. Outside nucleotide metabolism, taurine and hypotaurine were modestly increased, and riboflavin was reduced without statistically significant differences in FAD or FMN. Reduced and oxidized glutathione, and their ratio, were unchanged. In addition, methionine-derived metabolites, including N-acetylmethionine and N-formylmethionine, increased, whereas methionine did not differ significantly (Table S2).

Collectively, these data show that hepatic *Nme3* depletion alters fasting-state liver metabolism, with the most prominent effects on purine catabolism and nucleotide pools. Given the mitochondrial localization of NME3, we next examined whether *Nme3* depletion was associated with alterations in mitochondrial structure and metabolic function.

### Loss of NME3 alters mitochondrial structure and hepatocyte metabolic function

Given the established role of NME3 in mitochondrial membrane dynamics^14,15^, we next examined whether hepatic *Nme3* depletion alters mitochondrial structure and metabolic function. Ultrastructural analysis of livers from fasted mice revealed a marked shift in mitochondrial morphology following *Nme3* knockdown, with mitochondria appearing smaller and less elongated than those in control livers (Fig. 5A). Quantitative morphometric analysis confirmed increased mitochondrial circularity together with reduced aspect ratio, perimeter, and area in sh*Nme3* livers (Fig. 5B). These findings indicate that loss of hepatic NME3 is associated with remodeling toward a smaller, rounder mitochondrial population.

**Figure 5.**
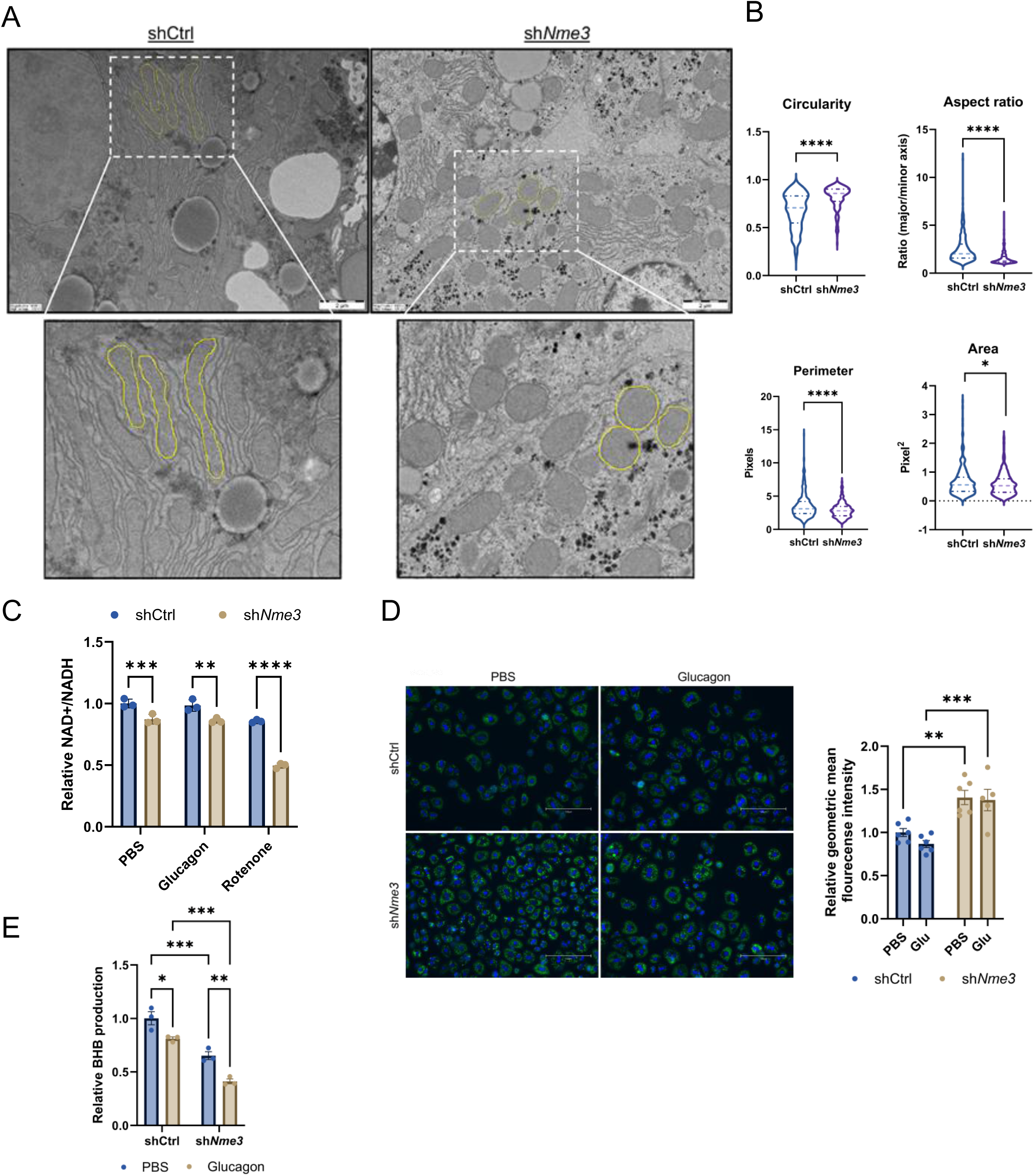
Hepatic *Nme3* knockdown alters mitochondrial morphology, cellular redox balance, and lipid handling. (**A**) Representative transmission electron micrographs of liver sections from shCtrl and sh*Nme3* mice fasted for 6 h before fixation. Dashed boxes indicate regions enlarged below, and yellow outlines trace selected mitochondrial profiles. Mitochondrial profiles in sh*Nme3* livers appear rounder and less elongated. (**B**) Violin plots of circularity, aspect ratio (major axis divided by minor axis), perimeter, and cross-sectional area for approximately 500 mitochondrial profiles per group, sampled across multiple fields. Circularity is dimensionless, with 1 indicating a perfect circle. Compared with shCtrl, sh*Nme3* profiles had higher circularity and lower aspect ratio, perimeter, and area. (**C**) Relative whole-cell NAD⁺/NADH ratio in primary hepatocytes isolated from shCtrl and sh*Nme3* mice, measured by an enzymatic cycling assay. Glucagon (100 nM) was applied for 3 h. Rotenone (25 nM) was added during the final hour. (**D**) Representative BODIPY fluorescence images (left) and flow cytometric quantification of relative geometric mean fluorescence intensity (right) in primary hepatocytes incubated for 20 h with oleate (100 µM) and palmitate (50 µM) in the presence of PBS or glucagon (100 nM). (**E**) Relative β-hydroxybutyrate (BHB) release from primary hepatocytes exposed to palmitate and oleate and treated with PBS or glucagon. Data in C-E are mean ± SEM. * P < 0.05, ** P < 0.01, *** P < 0.001, **** P < 0.0001.

To examine whether these structural changes were accompanied by altered mitochondrial polarization, we measured tetramethylrhodamine ethyl ester (TMRE) fluorescence in primary hepatocytes isolated from mice treated with AAV-sh*Nme3* or control AAV. Under basal conditions, sh*Nme3* hepatocytes exhibited significantly higher TMRE fluorescence than control cells, consistent with increased mitochondrial membrane potential (Fig. S3A). The separation between groups was less pronounced following glucagon stimulation. FCCP markedly reduced TMRE fluorescence in both groups, confirming the sensitivity of the signal to mitochondrial depolarization. Because whole-cell TMRE accumulation also depends on mitochondrial abundance, however, these measurements do not distinguish changes in membrane potential from differences in mitochondrial content.

We next assessed cellular redox homeostasis in these hepatocytes. *Nme3*-deficient cells exhibited a significantly lower NAD⁺/NADH ratio under basal conditions, indicating a shift toward a more reduced cellular redox state (Fig. 5C). This difference persisted following glucagon stimulation. To examine the contribution of mitochondrial NADH oxidation, we challenged the cells with rotenone to inhibit respiratory complex I. Rotenone decreased the NAD⁺/NADH ratio in both groups, but the reduction was substantially greater in *Nme3*-deficient hepatocytes. Thus, loss of NME3 renders hepatocyte redox balance particularly sensitive to restriction of complex I-dependent NADH oxidation. Although measurements in whole-cell extracts do not specifically report mitochondrial redox state, these findings suggest that mitochondrial NADH oxidation contributes to the altered cellular redox balance.

To further characterize the redox phenotype, we measured intracellular oxidant-sensitive fluorescence using DCFDA. Basal DCF fluorescence was similar in control and sh*Nme3* hepatocytes (Fig. S3B). Glucagon significantly increased fluorescence in control cells, whereas a smaller numerical increase was observed in sh*Nme3* hepatocytes. These observations do not establish a difference in the glucagon response between groups, but indicate that the altered NAD⁺/NADH balance following *Nme3* depletion was not accompanied by an apparent increase in basal DCF fluorescence. This assay reports cellular probe oxidation and does not identify the mitochondrial contribution to the signal.

Because the *in vivo* phenotype suggested altered lipid metabolism, we next examined fatty-acid handling in primary hepatocytes exposed to palmitate/oleate. sh*Nme3* hepatocytes accumulated more neutral lipid than control cells, as assessed by BODIPY staining, both under basal conditions and following glucagon stimulation (Fig. 5D). β-Hydroxybutyrate production was also lower in shNme3 hepatocytes and remained reduced following glucagon stimulation (Fig. 5E). Under these lipid-loaded conditions, ketone-body production provides an indirect readout of mitochondrial fatty-acid utilization, as fatty-acid oxidation supplies acetyl-CoA for ketogenesis. Although these measurements do not directly establish β-oxidation flux, reduced β-hydroxybutyrate production together with increased intracellular lipid accumulation is consistent with impaired mitochondrial utilization of fatty acids following *Nme3* depletion.

Together, these findings demonstrate that hepatic *Nme3* depletion is associated with altered mitochondrial morphology, increased basal TMRE accumulation, and a more reduced cellular NAD⁺/NADH balance, accompanied by reduced ketone-body production and increased neutral lipid accumulation.

### NME3 contributes to glucagon-responsive mitophagy in hepatocytes

Previous studies have implicated NME3 in hypoxia-induced mitophagy through stabilization of DRP1 and in mitophagy following mitochondrial depolarization through regulation of phosphatidic acid signaling and PRKN activation^16,17^. Given these findings, together with the alterations in mitochondrial morphology and metabolic function associated with hepatic *Nme3* depletion, we next examined whether NME3 contributes to mitochondrial quality control during glucagon stimulation. In primary hepatocytes transfected with control siRNA, glucagon increased the abundance of lipidated LC3B-II, whereas this response was attenuated following *Nme3* silencing (Fig. 6A). *Nme3* depletion also reduced LC3B-II accumulation following treatment with deferiprone (DFP), indicating that its effect on this autophagy-associated response was not restricted to glucagon stimulation. CREB and AMPK phosphorylation were comparable between control and sh*Nme3* hepatocytes after glucagon stimulation, suggesting these effects are not mediated by altered glucagon signaling (Fig. S4).

**Figure 6.**
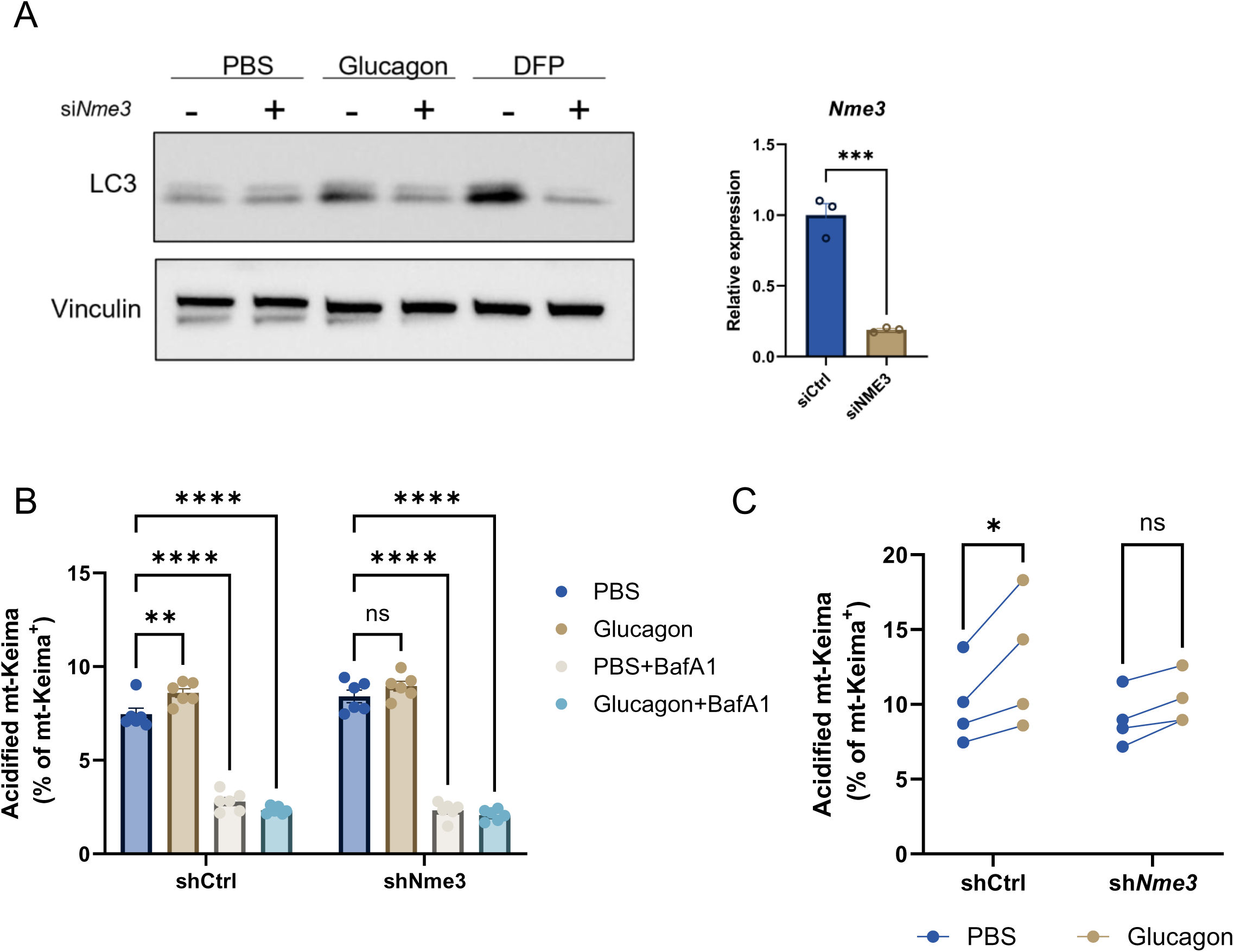
LC3B-II accumulation and mt-Keima acidification after Nme3 knockdown in primary mouse hepatocytes. (**A**) LC3 immunoblot of hepatocytes transfected with control or Nme3-targeting siRNA and treated with PBS, glucagon, or deferiprone (DFP). Vinculin served as a loading control. Relative Nme3 mRNA expression is shown at right to verify knockdown. (**B**) Flow cytometric measurement of the percentage of mt-Keima-positive hepatocytes with an acidified mt-Keima signal, a readout of mitochondrial delivery to acidic lysosomes. Hepatocytes from one shCtrl mouse and one shNme3 mouse were treated with PBS or glucagon (100 nM) for 6 h. Bafilomycin A1 (BafA1, 200 nM) was added for the final 1.5 h where indicated to inhibit lysosomal acidification. Each dot represents one well, with six wells per condition. (**C**) Summary of the PBS and glucagon conditions across four independent experiments. Each connected pair represents the PBS and glucagon measurements from the same hepatocyte isolation. Each experiment included one shCtrl and one shNme3 mouse. Bars in A and B show mean ± SEM. * P < 0.05, ** P < 0.01, *** P < 0.001, **** P < 0.0001. ns, not significant.

To assess mitochondrial delivery to lysosomes more directly, we performed flow cytometric analysis of primary hepatocytes expressing the pH-sensitive mitochondrial reporter mt-Keima. Glucagon increased the proportion of cells exhibiting an acidified mt-Keima signal in control hepatocytes, consistent with increased mitochondrial delivery to acidic lysosomes (Fig. 6B, C). In sh*Nme3* hepatocytes, glucagon produced a smaller increase that did not reach statistical significance, suggesting reduced responsiveness to glucagon stimulation. Bafilomycin A1 markedly reduced the acidified mt-Keima signal in both groups, consistent with the dependence of this readout on lysosomal acidification.

Together, these findings show that *Nme3* depletion attenuates stimulus-induced LC3B-II accumulation and suggest that NME3 contributes to the mitophagic response to glucagon. These results support a role for NME3 in hormonally regulated mitochondrial quality control in hepatocytes, extending its previously described involvement in mitophagy during hypoxia and mitochondrial depolarization.

## Discussion

In this study, we identify NME3 as a glucagon-responsive mitochondrial protein that contributes to hepatic metabolic adaptation during fasting. Glucagon increased NME3 abundance in mitochondrial fractions, while hepatic NME3 depletion altered mitochondrial morphology, disrupted hepatocyte redox balance and fatty-acid handling, and attenuated the mitophagic response to glucagon. These cellular changes were accompanied by lower fasting glycemia and elevated circulating NEFA in chow-fed mice, linking hepatic NME3 function to systemic substrate homeostasis. Together, these findings position NME3 at the intersection of glucagon signaling, mitochondrial organization, and hepatic metabolism. The transition to fasting places changing demands on hepatocyte mitochondria, which must accommodate increased delivery of lipid-derived substrates while supporting the energetic and biosynthetic requirements of hepatic glucose production. Meeting these demands may require coordinating metabolic activity with mechanisms that maintain mitochondrial structure and quality. Our findings support a model in which glucagon engages mitochondrial quality-control pathways as part of this adaptive response, with NME3 linking hormonal stimulation to mitochondrial turnover. This framework suggests that glucagon-responsive mitophagy helps maintain a mitochondrial population suited to fasting-associated metabolic demands. It also provides a basis for investigating how mitochondrial remodeling and quality control contribute to the hepatic consequences of sustained glucagon receptor activation.

Glucagon regulation of NME3 provides a potential mechanism through which hormonal signals engage mitochondrial adaptation. Glucagon increased NME3 abundance in mitochondrial fractions without a detectable change in *Nme3* mRNA, suggesting regulation at the level of protein synthesis, stability, or mitochondrial association. Because our measurements were performed in enriched mitochondrial fractions, they do not distinguish an increase in total cellular NME3 from redistribution of an existing protein pool or increased retention at mitochondrial membranes. These possibilities have different implications for how glucagon modifies the mitochondrial proteome and will require parallel measurements of NME3 abundance in whole-cell and subcellular fractions. Cycloheximide prevented the glucagon-associated increase in mitochondrial FLAG-NME3, indicating that ongoing protein synthesis is required for this response. This finding could reflect increased synthesis of NME3 itself or synthesis of another protein that supports its stability or mitochondrial association. Using an exogenously expressed construct further suggests that the response can occur without regulation through the endogenous *Nme3* promoter. However, the present experiments do not establish whether glucagon selectively enhances NME3 translation or whether continued translation permits another regulatory process. H-89 did not markedly diminish the glucagon-induced increase in mitochondrial FLAG-NME3. Together with the absence of a canonical PKA phosphorylation consensus motif in NME3, this observation suggests that its regulation involves a PKA-independent mechanism. Nevertheless, the absence of a consensus motif does not exclude noncanonical phosphorylation or indirect regulation through PKA-dependent effectors. Defining the upstream signaling pathway and the relative contributions of protein synthesis, turnover, and mitochondrial recruitment will clarify how glucagon regulates NME3 availability at the mitochondrial surface.

NME3 has emerged as a regulator of mitochondrial dynamics and quality control through several mechanisms. Its interaction with phosphatidic acid promotes mitochondrial tethering and fusion, while its involvement in hypoxia-induced mitophagy has been linked to stabilization of DRP1^15,16^. More recently, NME3 was shown to support PLD6-dependent phosphatidic acid signaling that enables PRKN activation following mitochondrial depolarization^17^. These studies suggest that NME3 helps organize mitochondrial membranes and associated protein complexes, providing a potential basis for its participation in distinct mitochondrial remodeling responses. The smaller, rounder mitochondria observed following hepatic NME3 depletion are consistent with its established role in mitochondrial fusion. However, static ultrastructural measurements cannot distinguish reduced fusion from increased fission or altered mitochondrial turnover. Importantly, this morphological phenotype was accompanied by reduced stimulus-induced LC3B-II accumulation and a smaller glucagon-associated increase in acidified mt-Keima signal. The coexistence of altered mitochondrial morphology and a reduced mitophagic response suggests that NME3 contributes to both mitochondrial organization and stimulus-responsive turnover. Whether these effects reflect a shared membrane-organizing function of NME3 or arise through distinct mechanisms remains to be determined. One possibility is that NME3 loss impairs the membrane organization required for both fusion and subsequent engagement of the mitophagy machinery, allowing a smaller mitochondrial population to persist despite reduced stimulus-responsive turnover. The reduced LC3B-II response to deferiprone further suggests that NME3 supports processes shared by multiple stimuli, although it remains unclear whether this reflects effects on general autophagy or selective mitochondrial turnover. Glucagon-responsive mitophagy also has an established physiological context in the liver. Previous studies demonstrated mitochondrial sequestration during nutrient deprivation and glucagon treatment, and identified BNIP3 as a mediator of hepatic mitophagy and metabolic homeostasis^13,24^. Our findings extend NME3’s role to this hormonal setting and suggest that its membrane-associated functions cooperate with mitophagy receptors such as BNIP3 to support mitochondrial turnover during fasting. Such coordination could help adjust mitochondrial composition and functional capacity as hepatocytes change their substrate utilization. It remains to be determined whether the glucagon response engages the NME3-dependent mechanisms identified during hypoxia or depolarization, or a distinct receptor-mediated pathway.

The metabolic consequences of NME3 depletion link altered mitochondrial organization to changes in redox balance and substrate handling. The lower NAD⁺/NADH ratio and greater sensitivity to complex I inhibition suggest an altered balance between NADH generation and oxidation, although whole-cell measurements do not resolve individual NAD pools. Impaired NADH reoxidation could constrain oxidative metabolism, potentially contributing to increased lipid accumulation and reduced β-hydroxybutyrate production in lipid-loaded hepatocytes. Together, these findings are consistent with reduced mitochondrial fatty-acid utilization, while recognizing that ketone production also depends on ketogenesis regulation. The higher basal TMRE fluorescence suggests altered regulation of mitochondrial membrane potential following NME3 depletion. Its coexistence with a lower NAD⁺/NADH ratio and reduced fatty-acid utilization indicates that increased polarization should not be interpreted as evidence of improved mitochondrial function. The mechanisms underlying this change remain unresolved. The DCFDA measurements provided no evidence of increased bulk cellular oxidant accumulation following NME3 depletion under the conditions examined. Alterations in purine and pyrimidine metabolites further implicate nucleotide homeostasis in this response. These changes could reflect the nucleotide phosphotransferase activity of NME3 or secondary effects on nucleotide synthesis, salvage, and turnover. Nucleotide availability could also influence mitochondrial metabolism and GTP-dependent mitochondrial dynamics. Distinguishing these possibilities will help clarify the contributions of NME3’s catalytic and membrane-associated functions to the metabolic phenotype.

The reduction in fasting glycemia following hepatic NME3 depletion suggests that its mitochondrial functions contribute to the maintenance of glucose homeostasis during nutrient deprivation. The absence of a comparable effect in the fed state is consistent with a greater contribution when hepatic metabolism shifts toward fasting-associated substrate utilization. Changes in mitochondrial redox balance and lipid handling could alter the metabolic support for hepatic glucose production, although the present experiments do not directly establish reduced glucose production. Moreover, the lower starting glycemia limits interpretation of the tolerance tests as evidence of improved glucose tolerance or insulin sensitivity. Elevated circulating NEFA provides a complementary indication of altered fasting adaptation. Together with increased lipid accumulation and reduced ketone production in isolated hepatocytes, this finding raises the possibility that reduced hepatic fatty-acid utilization contributes to altered systemic lipid handling. However, circulating NEFA concentrations reflect the balance between release and clearance across multiple tissues, and their elevation cannot be assigned solely to impaired hepatic disposal. The coexistence of lower fasting glucose and altered lipid handling also emphasizes that reduced glycemia does not necessarily represent an overall improvement in metabolic function. Western diet feeding largely attenuated the fasting glucose and circulating NEFA phenotypes despite sustained hepatic *Nme3* knockdown. This nutritional dependence suggests that the systemic contribution of NME3 is shaped by the prevailing metabolic state. Increased substrate supply or compensatory changes in hepatic and extrahepatic pathways could diminish the consequences of NME3 depletion under these conditions. The loss of the systemic phenotype therefore does not establish restoration of mitochondrial function, but indicates that the effects observed during fasting in chow-fed mice cannot be directly extrapolated to diet-induced metabolic disease.

The mitochondrial actions of glucagon may be relevant to therapies that sustain glucagon receptor activation. The GLP-1/glucagon dual agonist survodutide and the GIP/GLP-1/glucagon triple agonist retatrutide reduced body weight and liver fat in randomized trials^25,26^. In diet-induced obese mice, a GIP/glucagon dual agonist with minimal GLP-1 receptor activity produced greater weight loss than in pair-fed controls^27^. In a human tracer study, acute glucagon infusion increased hepatic mitochondrial oxidation in participants with and without hepatic steatosis^28^. In diet-induced obese mice, a long-acting glucagon analog increased hepatic mitochondrial respiration and whole-body energy expenditure, with both responses depending on hepatic glucagon receptor signaling^29^. In preclinical models, the GLP-1/glucagon dual agonist cotadutide also altered hepatic mitochondrial turnover and improved mitochondrial function through glucagon receptor signaling^30^. These observations provide a physiological basis for considering mitochondrial regulation as a contributor to the metabolic benefits of glucagon agonism. Our findings suggest that mitochondrial remodeling and quality control help sustain these oxidative responses during prolonged receptor activation. Coordinated regulation of mitochondrial structure, substrate handling, and turnover may help hepatocytes accommodate sustained metabolic demand while maintaining a functionally appropriate mitochondrial population. Such adaptation could support hepatic lipid utilization and potentially contribute to the benefits of long-acting glucagon agonists and glucagon-containing co-agonists, alongside their effects on food intake and glucose homeostasis. NME3 represents one candidate component of this broader mitochondrial response to glucagon. The proposed therapeutic link remains untested, particularly under sustained agonist exposure in obesity. Determining whether disrupting mitochondrial quality control diminishes these agents’ effects on hepatic lipid metabolism or energy expenditure would help establish the functional importance of this adaptive response.

Several questions remain unresolved. The mechanism underlying the glucagon-induced increase in mitochondrial NME3 abundance requires further definition, as do the relative contributions of its nucleotide phosphotransfer activity and membrane-associated functions. Although NME3 depletion affects both mitochondrial metabolism and glucagon-responsive mitophagy, our experiments do not establish whether impaired mitochondrial turnover drives the metabolic phenotype or whether these effects arise through parallel mechanisms. Rescue experiments that distinguish NME3’s catalytic and membrane-associated functions, together with direct measurements of metabolic flux, will help resolve these relationships.

Our findings identify NME3 as a component of the hepatic mitochondrial response to glucagon and support a role for mitochondrial organization and quality control in adaptation to fasting. This broader mitochondrial response may also contribute to the metabolic benefits of sustained glucagon receptor activation, providing a basis for investigating its relevance to glucagon-containing therapeutics.

## Materials and Methods

### Reagents

Dexamethasone (Sigma, D4902), glucagon (Sigma, G2044), sodium pyruvate solution 100 mM (Biological Industries, 03-041-1B). Sodium L-lactate (Sigma, L7022-10G). l-glutamine solution (Sartorius, Israel, 03-020-1B). DMEM high glucose (Sartorius, Israel, 01-052-1A). DMEM low glucose (Sartorius, Israel 01-050-1A). DMEM with no glucose, no glutamine, and no sodium pyruvate (Sartorius, Israel, 01-057-1 A). Glucose (GO) assay kit (Sigma, GAGO20-1KT). Liberase Research Grade (Sigma, 5401119001). Fetal bovine serum (Sartorius, Israel, 04-007-1A).

### Animals and dietary interventions

Male C57BL/6JOlaHsd mice (6-8 weeks old) were purchased from Envigo and housed under specific pathogen-free (SPF) conditions at the Hebrew University of Jerusalem. Mice were maintained at 22 ± 2°C, 40-70% relative humidity under a 12 h light/12 h dark cycle with ad libitum access to food and water. For dietary intervention studies, mice were maintained on either a standard chow diet or a high-fat/high-sucrose Western diet (45% kcal fat, 40% kcal carbohydrates; TD.08811, Teklad). In Western diet experiments, mice were switched to the diet at approximately 11 weeks of age and maintained on the diet for 8 weeks. In most experiments, 6-8 mice were included per group. Animals were excluded only in cases of technical failure, including unsuccessful viral delivery, failed hepatocyte isolation, or poor-quality samples that did not meet predefined quality criteria. All animal procedures were approved by the Institutional Animal Care and Use Committee (IACUC, HU-25-17965) of the Hebrew University of Jerusalem and conducted in accordance with institutional guidelines.

### Adeno-associated viruses (AAVs) and *in vivo* viral delivery

AAV vectors used in this study were generated by the Viral Core Facility of the Hebrew University of Jerusalem. For liver-directed gene manipulation, mice were injected via the tail vein with AAV vectors encoding shRNA against *Nme3* (AAV-sh*Nme3*), a non-targeting control shRNA (AAV-shCtrl), FLAG-tagged NME3 (AAV-Tbg-NME3-FLAG), or the mitochondrial mitophagy reporter mt-Keima (AAV-CAG-mt-Keima), as indicated in each experiment. For viral administration, mice received 0.2-1.0 × 10^11^ genome copies diluted in 100 μL sterile saline via tail vein injection. Control groups received the corresponding control vectors. Animals were injected at approximately 6 weeks of age and maintained under the experimental conditions described above prior to downstream analyses.

### Primary mouse hepatocyte isolation and culture conditions

Primary hepatocytes were isolated using a Liberase perfusion technique. Mice were sacrificed by isoflurane inhalation, and the liver was perfused via the vena cava with HBSS (0.5 mM EDTA, 25 mM HEPES, calcium-free, magnesium-free, phenol red-free; Sartorius Israel, Cat. 02-018-1A). During perfusion, the portal vein was clamped for 5 s after being cut. Next, 10 mL of digestion buffer containing 25 μg/mL Liberase was perfused. The liver was excised, rinsed with 10 mL of dPBS (Sartorius Israel, Cat. 02-023-1A), and gently scraped. The tissue was suspended in 20 mL of plating medium and passed through a 70-μm cell strainer. Live hepatocytes were separated using a Percoll gradient and plated in plating medium (high-glucose DMEM supplemented with 10% FBS, 2 mM pyruvate, 1% penicillin/streptomycin, 0.1 μM insulin, and 1 μM dexamethasone). After 3-4 h, the medium was replaced with maintenance medium (low-glucose DMEM supplemented with 0.2% BSA, 4 mM L-glutamine, 1 mM pyruvate, 1% penicillin/streptomycin, 1 nM insulin, and 0.1 μM dexamethasone). For hormonal stimulation experiments, hepatocytes were maintained in hormone-free medium for 3-12 h followed by stimulation with 100 nM glucagon as indicated.

### siRNA-mediated *Nme3* silencing

Primary mouse hepatocytes were reverse-transfected at plating with Lipofectamine RNAiMAX Transfection Reagent (Thermo Fisher Scientific, 13778075) and a pool of three siRNAs targeting mouse *Nme3* (IDT) or a non-targeting control siRNA. siRNAs were used at a final concentration of 10 nM. Cells were incubated for 20 h prior to subsequent experimental treatments. Knockdown efficiency was verified by qPCR.

### Isolation of mitochondrial fractions from primary hepatocytes

Freshly isolated primary mouse hepatocytes were seeded on 10-cm plates, maintained on hormonal starvation medium for ∼16 h, and then treated with glucagon (100 nM) for 3 h in a fresh medium. Following treatment, cells were collected by centrifugation at 500 × g for 5 min at 4°C, washed once with ice-cold PBS, and centrifuged again at 500 × g for 5 min at 4°C. Cell pellets were resuspended in 3 mL of hypotonic buffer (83 mM sucrose, 10 mM MOPS, pH 7.2) supplemented with protease and phosphatase inhibitors and incubated on ice for 2 min. Cells were subsequently homogenized using a Dounce homogenizer (20 strokes), after which 3 mL of hypertonic buffer (250 mM sucrose, 30 mM MOPS, pH 7.2) supplemented with protease and phosphatase inhibitors was added to restore isotonic conditions. Homogenates were centrifuged twice at 100 × g for 5 min at 4°C to remove nuclei, unbroken cells, and large debris. The resulting supernatants were centrifuged at 9,000 × g for 15 min at 4°C to pellet crude mitochondrial fractions. The supernatants were retained as cytosolic fractions. Mitochondrial pellets were washed in Media A (320 mM sucrose, 10 mM Tris-HCl, 1 mM EDTA, pH 7.2) supplemented with protease and phosphatase inhibitors and centrifuged again at 9,000 × g for 15 min at 4°C. The final mitochondrial pellets were resuspended in Media A, and protein concentration was determined using the BCA assay.

### Mitochondrial protease protection assay

To reduce cytosolic contamination before proteomic analysis, we subjected isolated mitochondrial fractions to mild trypsin digestion^18^. Briefly, 400 μg of mitochondrial protein was incubated with 5 μg trypsin in buffer A for 20 min at room temperature with end-over-end rotation. Control samples were incubated in buffer A without trypsin. Proteolysis was terminated by addition of fetal bovine serum (FBS), and mitochondria were recovered by centrifugation at 10,000 × g for 2 min at 4°C. Mitochondrial pellets were washed twice with buffer A and centrifuged between washes to remove residual trypsin and digested proteins. Following trypsin treatment, mitochondrial samples were kept stored at −80°C until processed for label-free quantitative proteomic analysis.

### Sample preparation and mass spectrometry analysis

Samples were prepared for mass spectrometry analysis as previously described^31^. The protein samples were brought to 8.5 M urea, 100 mM ammonium bicarbonate and 10 mM DTT. Protein amount was determined using Bradford readings. The samples were reduced (60°C for 30 min), modified with 35.2 mM iodoacetamide in 100 mM ammonium bicarbonate (room temperature for 30 min in the dark) and digested in 1.5 M urea, 17.6 mM ammonium bicarbonate with modified trypsin (Promega), overnight at 37°C in a 1:50 (w/w) enzyme-to-substrate ratio. An additional digestion with trypsin was done for 4 h at 37°C in a 1:100 (w/w) enzyme-to-substrate ratio. The tryptic peptides were desalted using an in-house-prepared C18 StageTip, dried and resuspended in 0.1% formic acid in 2% acetonitrile. The resulting peptides were analyzed by LC–MS/MS using a Q Exactive HF mass spectrometer coupled to an EASY-nLC 1200 nano-HPLC system (Thermo Fisher Scientific). Peptides were loaded in solvent A (0.1% formic acid in water) onto a custom-packed capillary column (30 cm × 75 µm inner diameter) containing ReproSil C18-Aqua resin (Dr. Maisch GmbH, Germany). Peptides were separated using a linear gradient of 6–30% solvent B (80% acetonitrile containing 0.1% formic acid) over 120 min, followed by an increase from 30% to 95% B over 15 min and a 15-min hold at 95% B. The flow rate was 0.15 µL/min. Mass spectrometry was performed in positive ionization mode using data-dependent acquisition. Full MS scans (m/z 300–1800) were acquired at a resolution of 120,000, followed by higher-energy collisional dissociation (HCD) of the 20 most abundant precursor ions with charge states greater than one, using a normalized collision energy of 27. MS/MS spectra were acquired at a resolution of 15,000. Automatic gain control (AGC) targets were set to 3 × 10⁶ and 1 × 10⁵ for MS1 and MS/MS scans, respectively. The intensity threshold for triggering MS/MS acquisition was 1.3 × 10⁵, and dynamic exclusion was enabled for 20 s.

### Proteomics data analysis

The mass spectrometry data was analyzed using the MaxQuant software version 1.5.2.8^31^ for peak picking and identification using the Andromeda search engine, searching against the *Mus musculus* proteome from the UniProt database with a mass tolerance of 4.5 ppm for the precursor masses and 20 ppm for the fragment ions. Methionine oxidation and protein N-terminus acetylation were accepted as variable modifications and carbamidomethylation on cysteine was accepted as a static modification. The minimum peptide length was set to seven amino acids, and a maximum of two miscleavages was allowed. Protein levels were quantified by label-free analysis using the same software. Peptide- and protein-level false discovery rates (FDRs) were filtered to 1% using the target-decoy strategy. The protein table was filtered to eliminate identifications from the reverse database and common contaminants, and single-peptide identifications. Protein intensities were processed in Perseus^32^ (log2 transformation, filtering for valid values and imputation of missing values). All subsequent normalization and statistical analyses were performed as described below. <u>Annotation</u>: Proteins were matched to the mouse MitoCarta3.0 inventory^33^, first by UniProt accession and then by gene symbol (698 of 1,453 protein groups). Sub-mitochondrial localization and pathway membership (MitoPathways) were taken from MitoCarta3.0. Non-mitochondrial proteins were assigned to compartments from Gene Ontology cellular-component annotations, in the following order of priority: peroxisome, endoplasmic reticulum, Golgi/plasma membrane/endolysosome, nucleus (without cytosolic annotation), cytosol, secreted. Catalase was assigned to peroxisomes. The contribution of each compartment to each sample was calculated from summed MaxQuant raw intensities. Coverage of the liver mitochondrial proteome was assessed against the MitoCarta3.0 proteins detected in mouse liver mitochondria (n = 694; MitoCarta3.0 tissue mass spectrometry^33^, stratified into quartiles by liver abundance. <u>Normalization:</u> Because the proportion of mitochondrial protein can differ between preparations, abundances were normalized to mitochondrial content, as described previously^34,35^. Each sample was scaled by the median deviation of MitoCarta3.0 matrix and inner-membrane proteins, quantified in all samples with ≥2 peptides (n = 557). We excluded outer-membrane and intermembrane-space proteins from the reference because they are most exposed to protease treatment. To confirm that conclusions did not depend on this step, all analyses were repeated using MaxLFQ^31^ intensities normalized to total protein. Mitochondrial normalization changed all log2 fold changes by the same constant (−0.06 log2) and therefore did not alter the ranking of proteins or comparisons between them. With normalization to total protein, NME3 was increased 1.55-fold (p = 0.006, moderated *t*-test; p = 0.014, Student’s *t*-test), compared with 1.49-fold (p = 0.006) after mitochondrial normalization. The number of proteins differing at nominal p < 0.05 was similar (113 vs. 114, of which 91 were shared), and no protein reached FDR < 0.1 with either approach. Results with both normalizations are provided in Table S1. <u>Compartment and pathway analyses</u>: Differences in log2 fold change between compartments or sub-mitochondrial locations were assessed with two-sided Mann-Whitney tests. For the comparison of intermembrane-space proteins with other mitochondrial proteins, proteins with major extramitochondrial pools (SOD1, catalase, FASN, PRDX4, HEBP1) and proteins with imputed values were excluded. Pathway-level changes are summarized as the median and interquartile range of log2 fold change among quantified members. Gene set enrichment analysis was performed on proteins ranked by the moderated t statistic, using a weighted Kolmogorov-Smirnov statistic. Significance was estimated from 10,000 random gene sets of matched size, with Benjamini-Hochberg correction. Gene sets were MitoCarta3.0 MitoPathways and sub-mitochondrial locations, Gene Ontology slim terms and KEGG pathways, restricted to sets of 8-600 quantified proteins. The analysis was performed both on all proteins and on MitoCarta3.0 proteins only. <u>Software</u>: Analyses were performed in Python (pandas, NumPy, SciPy), and figures were generated with Matplotlib or GraphPad Prism 10. Analysis code is available on request.

### Pyruvate, glucose, and insulin tolerance tests

Mice were fasted for 6 h (for the glucose tolerance test (GTT) and the pyruvate tolerance test (PTT)) or 4 h (for the insulin tolerance test (ITT). For PTT, mice were orally gavaged with a 25% pyruvate solution in Dulbecco’s PBS (dPBS) at a dose of 2.5 g/kg. For GTT, mice were gavaged with a 20% D-glucose solution in dPBS at a dose of 2 g/kg. For ITT, mice received an intraperitoneal injection of 0.75 U/kg insulin. Blood glucose levels were measured at the indicated time points following injection.

### Serum free fatty acids and triglycerides measurements

Mice were fasted for 6 h before blood collection via cardiac puncture. The blood was allowed to clot, and serum was separated by centrifugation before being stored at −80°C for subsequent analysis. Serum free fatty acids (FFA) were measured using the NEFA-HR kit (FUJIFILM, Cat. No. 270-77000), triglyceride levels were assessed using the Triglyceride Assay Kit (Sigma-Aldrich, Cat. Nos. F6428 and T2449), according to the manufacturers’ instructions.

### Hepatic free fatty acid determination

Livers were collected from mice following a 6-h fast. Approximately 50 mg of frozen pulverized liver tissue was homogenized in 800 µL PBS. An aliquot of 400 µL homogenate was mixed with 800 µL chloroform:methanol (2:1, v/v) and centrifuged at maximum speed. The lower organic phase was transferred to a new tube and allowed to evaporate overnight in a chemical hood. Dried lipids were reconstituted in 50-200 µL of a solution containing 60% butanol and 40% Triton X-100:methanol (2:1, v/v). Free fatty acid (FFA) levels were determined using the NEFA-HR(2) assay kit (FUJIFILM Wako Chemicals, Cat. No. 270-77000) according to the manufacturer’s instructions. FFA concentrations were normalized to total protein content measured by bicinchoninic acid (BCA) assay in the corresponding liver homogenates.

### Hepatic triglyceride determination

Livers were collected from 6-hour-fasted mice, and triglycerides were extracted from approximately 50 mg of pulverized liver tissue. The tissue was homogenized in 800 µL of PBS, and 400 µL of the homogenate was mixed with 800 µL of a 2:1 chloroform:methanol solution. After centrifugation at maximum speed, the lower lipid phase was transferred to a new tube and evaporated overnight in a chemical hood. The resulting lipids were reconstituted in 50 µL of a 60% butanol and 40% Triton X-114:methanol (2:1) solution. TG concentrations were measured after a 1:4 dilution with ethanol using the Triglyceride assay kit (Sigma). Results were normalized to protein content, determined by the QPro-BCA assay (Cyanagen).

### Metabolite extraction for polar metabolite analysis

Extraction and analysis of polar metabolites were conducted following previously established methods^36,37^, with minor modifications. Mouse liver, which was stored at −80°C, was ground to a fine powder (70-100 mg fresh weight) and extracted with 1 mL of pre-chilled (−20°C) methyl tert-butyl ether (MTBE):methanol (3:1, v/v). Samples were vortexed briefly, sonicated for 30 min in an ice-cold bath (with intermittent vortexing every 10 min), and then mixed with 0.5 mL of double-distilled water (DDW):methanol (3:1, v/v) containing labeled amino acid standards (^13^C and ^15^N; Sigma, 767964; 1:500 final dilution). After thorough vortexing and centrifugation, the upper organic phase was removed. The remaining polar phase was extracted using an additional 0.5 mL MTBE. Polar phase extracts were collected and dried under a gentle nitrogen stream, and stored at −80°C.

### LC-MS analysis of polar metabolites

Dried polar extracts were reconstituted in 120 µL methanol:DDW (50:50, v/v), centrifuged twice, and 80 µL was transferred to UPLC vials. Analysis utilized an ACQUITY UPLC I-class system (Waters) coupled to a Q Exactive Plus Orbitrap mass spectrometer (Thermo Fisher Scientific) operating in negative ionization mode. Metabolites were separated using a SeQuant ZIC-pHILIC column (150 × 2.1 mm, 5 µm) with a corresponding guard column (Merck). Mobile phases comprised acetonitrile (ACN; phase B) and 20 mM ammonium carbonate with 0.1% ammonium hydroxide in DDW:ACN (80:20, v/v; phase A). The flow rate was 200 µL/min, and the column temperature was maintained at 45°C. The gradient was: 75% B (0–2 min), decreasing to 25% B by 14 min, holding at 25% B until 18 min, returning to 75% B at 19 min, and equilibration until 23 min. Injection volume was 2 µL. Mass spectra were acquired in negative-ion heated electrospray ionization (HESI) mode over the mass range 70–1,050 m/z. Source parameters: capillary temperature 325°C, spray voltage 3.25 kV, sheath gas 40 units, auxiliary gas 10 units, auxiliary gas temperature 50°C. MS1 spectra were acquired at a 35,000 FWHM resolution, and MS/MS data collection was performed at a 17,500 FWHM resolution (3 m/z isolation window).

### Metabolomics data processing

Polar metabolite data were analyzed using TraceFinder v.5.1 software (Thermo Fisher Scientific). Metabolites were annotated based on accurate mass (mass error ≤ 5 ppm), retention time, and spectral libraries generated from injected standards. Metabolite peak areas were normalized to the internal-standard signals and tissue weight. Zero values were replaced with half the minimum detected value for the corresponding feature, followed by probabilistic quotient normalization (PQN), using the feature-wise median across all samples as the reference. Normalized abundances were log2-transformed, and differences between shCtrl and sh*Nme3* groups were assessed using moderated *t*-tests with empirical Bayes variance moderation. *P*-values were adjusted for multiple comparisons using the Benjamini–Hochberg false discovery rate (FDR) procedure. Metabolite ratios were calculated within individual samples prior to PQN normalization and compared between groups using Welch’s *t*-test on log2-transformed ratios. Metabolic pathway analysis was performed using MetaboAnalyst 6.0, with PQN-normalized metabolite abundances on a linear scale as input, with sample normalization disabled (PQN already applied), log transformation, and auto-scaling. Pathway enrichment was assessed using the Global Test (globaltest), and pathway impact was determined by topology analysis using relative betweenness centrality, based on the KEGG pathway library for *Mus musculus*.

### Liver glycogen determination

Approximately 50 mg of pulverized liver tissue was homogenized in 0.6 N perchloric acid (5 volumes per tissue weight). The homogenate was centrifuged at 13,000 × g for 10 min, and 80 µL of the supernatant was neutralized with 40 µL of 1 M KHCO₃. The neutralized sample was diluted 1:20 in 0.2 M acetate buffer (pH 4.8) (8.09 g sodium acetate trihydrate, 2.4 mL 99% acetic acid, and made up to 500 mL in distilled deionized water). For glycogen quantification, 10 µL of the diluted sample or glycogen standard was incubated with 50 µL of 1 mg/mL amyloglucosidase (Sigma-Aldrich, Cat. A7420), prepared in acetate buffer, for 2 h at 37°C. Background glucose levels were determined by incubating the diluted samples with acetate buffer alone. After incubation, glucose levels were measured using the Glucose (GO) Assay Kit (Sigma-Aldrich, Cat. GAGO20), following the manufacturer’s protocol. Glycogen content was calculated by subtracting the basal glucose level from the total glucose level and comparing the results to a standard curve.

### Real-time quantitative PCR analysis

Total RNA was extracted from primary hepatocytes using the NucleoSpin® RNA kit (Macherey-Nagel) according to the manufacturer’s instructions. Total RNA from liver tissues was extracted using TRIzol™ reagent (Thermo Fisher Scientific). Briefly, tissues were homogenized in TRIzol, followed by chloroform extraction, isopropanol precipitation, and washing of the RNA pellet with 70% ethanol. RNA pellets were dissolved in RNase-free water, and RNA concentration was determined prior to storage at −80°C. For both sample types, 1 μg of total RNA was reverse-transcribed into cDNA using the qScript™ cDNA Synthesis Kit (QuantaBio, Cat. 95047500). Quantitative PCR (qPCR) was performed using Luna Universal qPCR Master Mix (NEB, Cat. M3003E) on a C1000 Touch Thermal Cycler equipped with a CFX384 system (Bio-Rad). Gene expression levels were normalized to the housekeeping genes β2M and Rpl13. We analyzed the data using Bio-Rad CFX Maestro software.

### BODIPY staining and flow cytometry

Medium was supplemented with 100 µM oleic acid (Sigma-Aldrich, Cat. O1383) and 50 µM palmitic acid (Sigma-Aldrich, Cat. P0500). Following a 20-h incubation with the palmitic acid/oleic acid mixture in the presence of 100 nM glucagon or vehicle (PBS), the medium was removed, and cells were washed with dPBS. Cells were then incubated with BODIPY dye (D3922-493/503, 1:2,500 dilution of a 5 mM stock in dPBS) for 15 min at 37°C, followed by two washes with dPBS. For microscopy, cells were fixed with 4% paraformaldehyde for 30 min at room temperature, washed twice with dPBS, and imaged using an EVOS M5000 microscope (20× magnification). For flow cytometry analysis, BODIPY-stained cells were trypsinized in the presence of DNase I for 1 min at 37°C, neutralized with fetal bovine serum (FBS), collected, and centrifuged. Cells were then fixed using CytoFix/CytoPerm (BD Biosciences) for 20 min at room temperature, washed, resuspended in Perm/Wash buffer (BD Biosciences), and analyzed by flow cytometry. We processed data in FlowJo and calculated geometric mean fluorescence intensity (gMFI).

### Mitochondrial membrane potential measurement

Mitochondrial membrane potential (ΔΨm) was measured in primary mouse hepatocytes using tetramethylrhodamine ethyl ester (TMRE). Hepatocytes were seeded in black, clear-bottom 96-well plates and cultured overnight. Cells were treated with glucagon (100 nM) or vehicle (PBS) for 10 min at 37°C, with FCCP (5-10 μM) included as a positive control where indicated. Cells were then incubated with 25 nM TMRE in phenol red-free DMEM for 30 min at 37°C, protected from light, washed once with warm PBS, and maintained in fresh phenol red-free DMEM for fluorescence measurement. TMRE fluorescence was measured in live cells using a fluorescence microplate reader (exitation 540-550 nm, emission 575-590 nm). Background fluorescence was subtracted, and fluorescence values were normalized to protein content and expressed relative to the untreated control.

### Intracellular ROS measurement

Intracellular reactive oxygen species (ROS) levels were measured in primary mouse hepatocytes using the fluorogenic probe 2′,7′-dichlorodihydrofluorescein diacetate (DCFDA). Hepatocytes were seeded in black, clear-bottom 96-well plates and cultured overnight. Cells were incubated with 20 μM DCFDA in phenol red–free DMEM for 45 min at 37°C, protected from light. Following staining, the dye was removed, and cells were treated with glucagon (100 nM) or vehicle (PBS) in phenol red-free DMEM for 3 h. Fluorescence was measured immediately in live cells using a fluorescence microplate reader (excitation 485 nm, emission 535 nm). Background fluorescence was subtracted, and fluorescence values were normalized to protein content and expressed relative to the untreated control.

### Intracellular NAD^+^/NADH

Intracellular NAD⁺ and NADH levels were measured using an enzymatic cycling assay as previously described^38^. Briefly, 2.5 × 10⁶ cells were seeded in 10-cm culture dishes. Cells were treated with glucagon (100 nM) for 3 h. During the final 1 h of incubation, rotenone (25 nM) was added to the culture medium. Following treatment, cells were washed with cold dPBS, scraped into 5 mL dPBS, and centrifuged at 1,000 × g for 5 min at 4°C. The cell pellet was resuspended in 500 μL of extraction buffer (20 mM nicotinamide, 20 mM NaHCO₃, 100 mM Na₂CO₃) and centrifuged at 1,200 × g for 15 min at 4°C. For NADH determination, 250 μL of the supernatant was incubated at 60°C for 30 min to decompose NAD⁺. Both heated (NADH) and unheated (total NAD) samples were used for analysis. A reaction mixture containing 160 μL of NAD-cycling buffer (100 mM Tris-HCl, pH 8.0; 0.5 mM thiazolyl blue; 1 mM phenazine ethosulfate; 1% BSA) and 5 units of alcohol dehydrogenase (ADH) was added to each well of a 96-well plate containing 20 μL of sample. After incubation for 1 min at 30°C in the dark, absorbance at 570 nm was measured. Subsequently, 20 μL of 6 M ethanol was added to initiate the cycling reaction, and the change in absorbance at 570 nm was recorded every 30 s for 10 min.

### Acidified mt-Keima measurements

Mice received a single co-injection of AAV-CAG-mt-Keima together with AAV8-shNme3 or AAV8-shCtrl, 0.5 × 10¹¹ vg of each virus (1 × 10¹¹ vg total per mouse), delivered by tail vein injection. Primary hepatocytes were isolated 2-3 weeks later, plated on 12-well plates at 2.5 × 10⁵ cells per well, and treated the following day. Cells were exposed to glucagon (100 nM) or vehicle (PBS) for 6 h; where indicated, bafilomycin A1 (200 nM) was added for the final 1.5 h of the glucagon treatment. Each experiment used one shCtrl and one shNme3 animal. All eight conditions (shCtrl or shNme3 × PBS or glucagon × ± bafilomycin A1) were prepared in six replicate wells and processed as six interleaved blocks, each containing one well of every condition, so that acquisition order was orthogonal to treatment. Cells were harvested after medium was aspirated; 200 µL TrypLE Express was added per well, and the monolayer was dissociated by gentle agitation. Dissociation was stopped by adding 600 µL HBSS supplemented with 1% (v/v) FBS, 1 mM MgCl₂, 10 mM HEPES pH 7.4, and 0.15 μg/mL DNase I; MgCl₂ and DNase I were included to prevent cell aggregation. The suspension was passed through a 35-µm filter directly into tubes and acquired immediately. Samples were acquired on an Agilent NovoCyte Quanteon (model 4016) using an FSC-H threshold of 100,000 and a stopping condition of 100,000 events or 50 µL, whichever was reached first. The neutral (mitochondrial) form of mt-Keima was excited by the 405-nm laser, and the acidic (lysosomal) form by the 561-nm laser; both were collected through a 615/20 bandpass filter (channels V615-A and Y615-A, respectively). Detector voltages were held constant across all experiments (V615-A, 2.954 V; Y615-A, 3.897 V), and no compensation was applied between the two channels, as both report the same fluorophore excited by different lasers. Hepatocytes from uninjected wild-type mice were acquired in each session as a negative control. Data were analyzed in FlowJo v10.0.7 using a fixed gating hierarchy applied identically to every sample: hepatocytes (FSC-A ≥ 2.5 × 10⁵, SSC-A ≥ 1.5 × 10⁵) → single cells (FSC-A/FSC-H between 1.0 and 1.7) → mt-Keima-positive (V615-A ≥ 3 × 10⁴, a threshold at which fewer than 0.1% of non-transgenic hepatocytes were positive) → acidified mt-Keima (Y615-A/V615-A > 1). The acidified fraction, the percentage of mt-Keima-positive single hepatocytes with a 561/405 ratio above 1, was the primary readout. Because replicate blocks differed systematically in baseline acidification, treatment effects were evaluated by paired (repeated-measures) tests across the six blocks.

### Statistical analysis

Data are presented as mean ± SEM. Statistical comparisons were performed using GraphPad Prism 9.0. ANOVA with Sidak-adjusted post hoc comparisons or an unpaired two-tailed Student’s *t*-test was used. A *p*-value < 0.05 was considered statistically significant.

## Acknowledgments

We thank the Smoler Proteomics Center at the Technion - Israel Institute of Technology for performing the proteomic analyses. This work was supported by the Israel Science Foundation (ISF grant No. 2033/26 to K.S.). The work of S.M. and M.I. was supported by the Vera and John Schwartz Family Center for Metabolic Biology at the Weizmann Institute of Science (Rehovot, Israel).

## Use of AI tools

During this study, the authors used Claude as an analytical assistant. Claude was used to (i) help analyze the proteomics data to put NME3 in context, including comparing its MS signal and glucagon response with those of other inner mitochondrial membrane proteins and with proteins from other subcellular compartments; (ii) help choose and implement the normalization and statistical approach for the liver metabolomics (probabilistic quotient normalization and moderated t-tests); and (iii) advise on the design, gating and analysis of the flow cytometry experiments (mt-Keima mitophagy and BODIPY lipid content). The authors reviewed and checked all AI-assisted code, analyses and interpretations, and re-ran them where applicable. The authors take full responsibility for the data, analyses and conclusions. ChatGPT was used to edit the manuscript text for language and readability.

---

**Figure S1.**
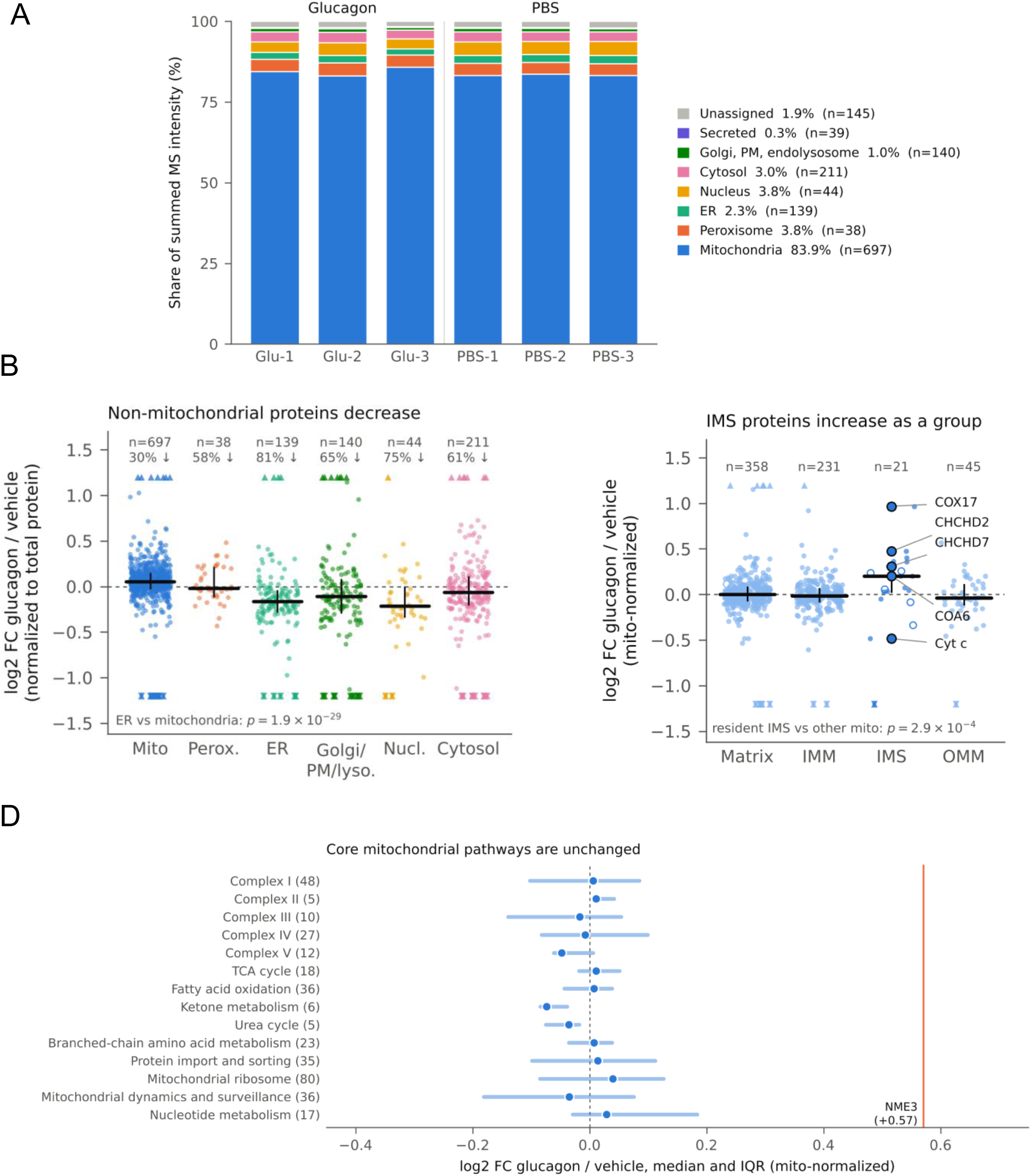
Composition and compartment-level changes of the mitochondrial fraction after glucagon stimulation. (**A**) Share of summed MS intensity contributed by each compartment in each sample. The key gives the mean share across samples and the number of proteins identified in each compartment. MitoCarta3.0 proteins account for 83-86% of signal in every sample. (**B**) log2 fold change (glucagon/vehicle) of each protein, normalized to total protein and grouped by compartment as in (A). Bars show the median and interquartile range. Labels give the number of proteins and the percentage decreased. Triangles mark values beyond ±1.2, plotted at the axis limit. p, Mann-Whitney test, ER versus mitochondrial proteins. (**C**) log2 fold change of MitoCarta3.0 proteins grouped by sub-mitochondrial location (MitoCarta3.0 annotation), after normalization to mitochondrial matrix and inner-membrane proteins. Bars show the median and interquartile range. Selected intermembrane-space (IMS) proteins are labeled. Open circles mark proteins with major extramitochondrial pools (SOD1, catalase, FASN, PRDX4, HEBP1) or with imputed values. These were excluded from the comparison of resident IMS proteins with all other mitochondrial proteins (Mann-Whitney test). IMM, inner mitochondrial membrane; OMM, outer mitochondrial membrane. (**D**) Median (dot) and interquartile range (bar) of log2 fold change for selected MitoCarta3.0 pathways, normalized as in (C). The number of quantified proteins is given in parentheses. The orange line marks NME3.

**Figure S2.**
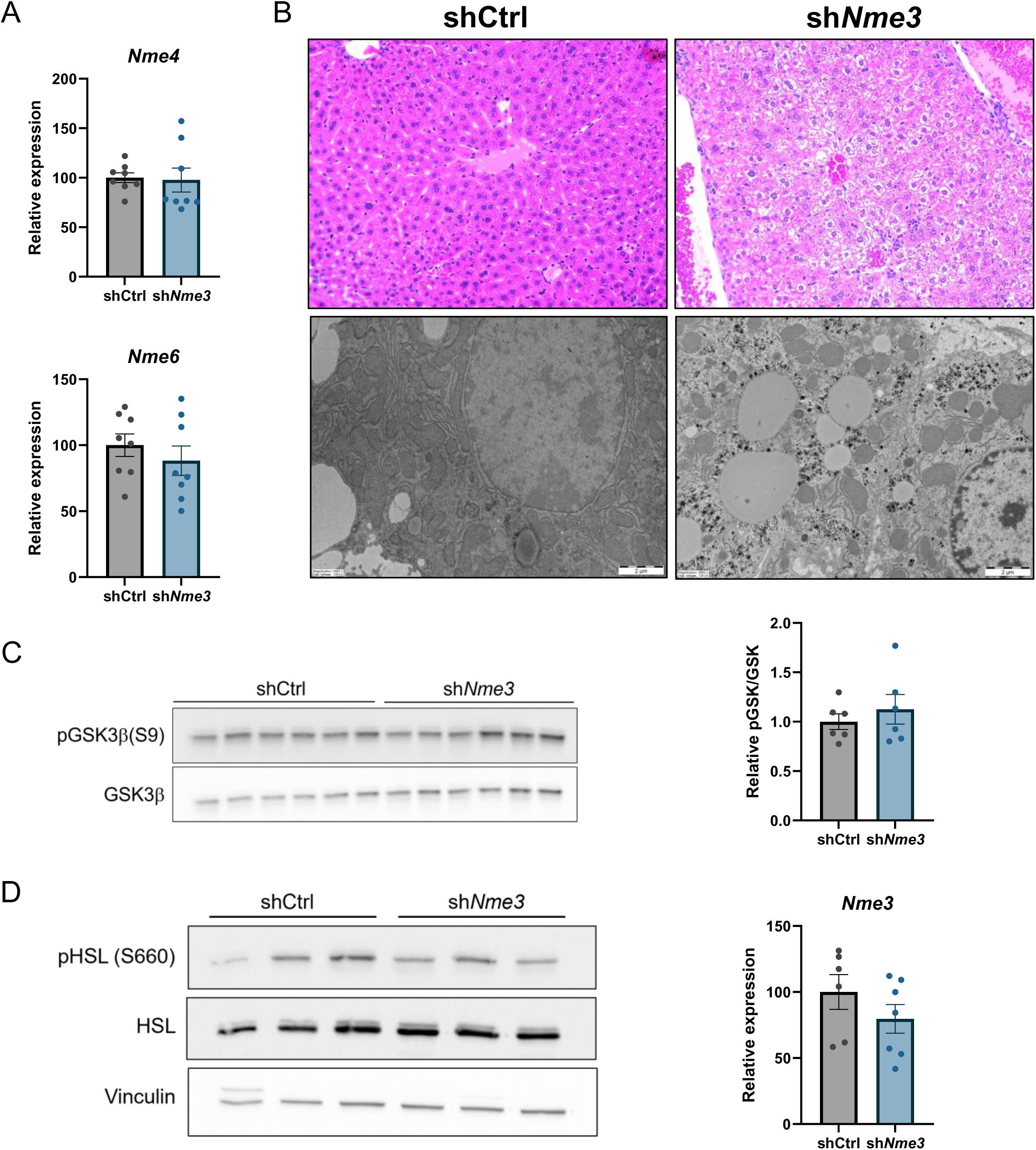
Liver histology and tissue measurements after liver-directed Nme3 knockdown. (**A**) Relative hepatic *Nme4* and *Nme6* mRNA expression in AAV-shCtrl and AAV-sh*Nme3* mice. (**B**) Representative hematoxylin and eosin (H&E)-stained liver sections (top) and transmission electron micrographs (bottom) from mice fasted for 6 h. The sh*Nme3* images show hepatocyte cytoplasmic clearing on H&E and focal clusters of electron-dense cytoplasmic granules on electron microscopy. (**C**) Immunoblots of hepatic GSK3β phosphorylated at Ser9 and total GSK3β (left), with quantification of the phosphorylated-to-total GSK3β ratio (right). (**D**) Hormone-sensitive lipase phosphorylation (pHSL) and relative *Nme3* mRNA expression in white adipose tissue (WAT) from the two groups. Quantitative data are shown as mean ± SEM. Each dot represents one mouse.

**Figure S3.**
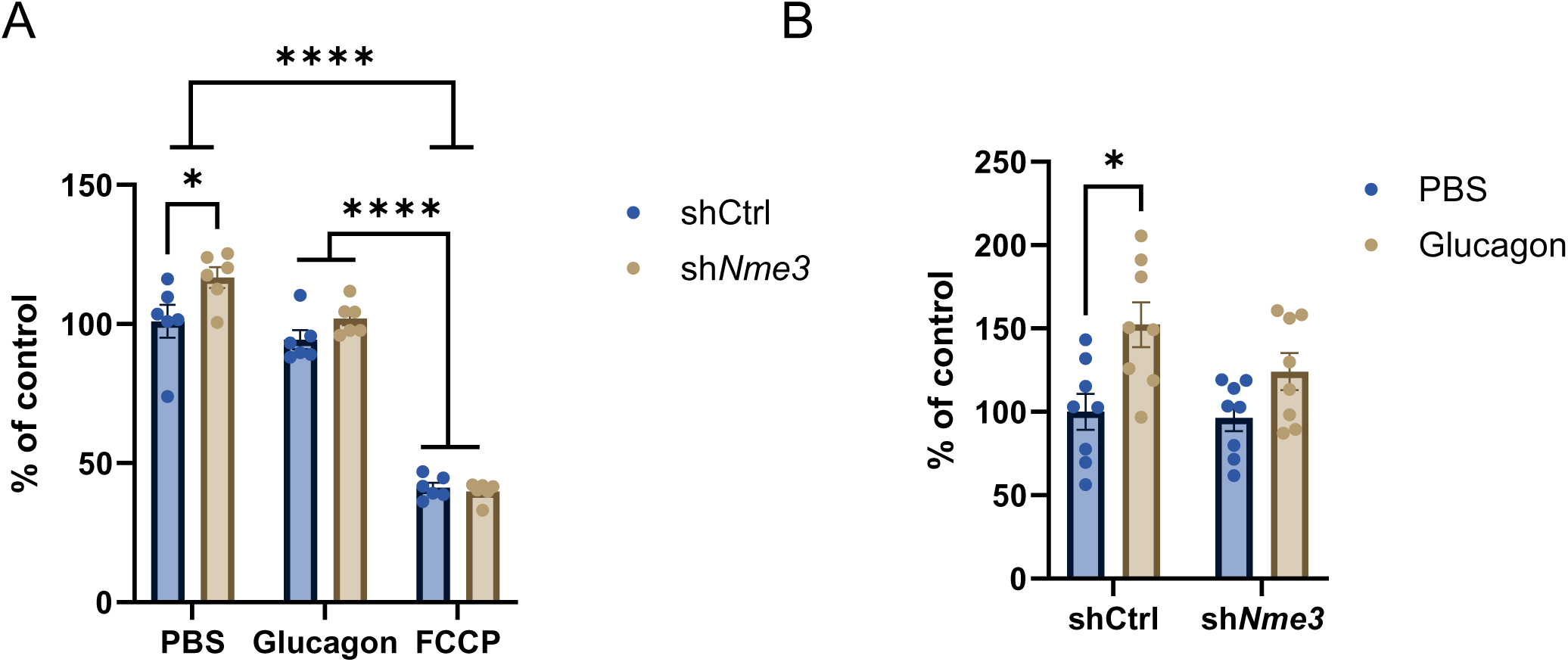
Cellular ROS and TMRE fluorescence in primary hepatocytes after hepatic *Nme3* knockdown. Primary hepatocytes were isolated from AAV-shCtrl and AAV-sh*Nme3* mice. (**A**) Tetramethylrhodamine ethyl ester (TMRE) fluorescence was measured as a readout of mitochondrial polarization after treatment with PBS or glucagon (100 nM) for 10 min. FCCP served as a mitochondrial depolarization control. (**B**) Total cellular ROS was assessed by DCFDA fluorescence after treatment with PBS or glucagon (100 nM) for 3 h. Fluorescence in both panels is expressed as a percentage of the PBS-treated shCtrl group. Data are mean ± SEM. * P < 0.05, **** P < 0.0001.

**Figure S4.**
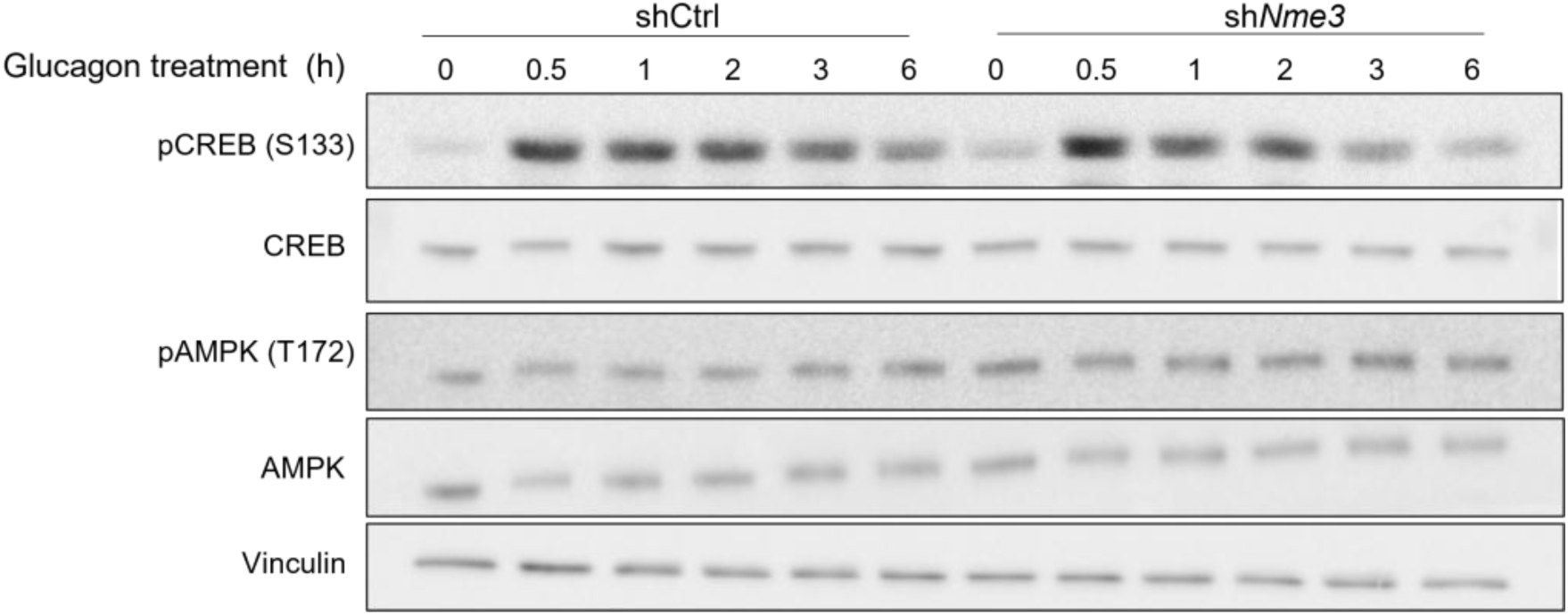
Time course of CREB and AMPK phosphorylation in glucagon-stimulated primary mouse hepatocytes. Control and *Nme3* knockdown hepatocytes were stimulated with 100 nM glucagon for 0.5, 1, 2, 3, or 6 h. The 0 h samples served as the unstimulated baseline. Immunoblots show CREB phosphorylated at Ser133, total CREB, AMPK phosphorylated at Thr172, and total AMPK. Vinculin served as a loading control.

